# A resting-state repertoire for diverse cortical task responses

**DOI:** 10.64898/2026.12.13.773642

**Authors:** Donghui Song, Xiaosong He, Ze Wang, Hengyi Rao

**Affiliations:** Department of Psychology, University of Science and Technology of China, Hefei 230026, CN; Department of Diagnostic Radiology and Nuclear Medicine, University of Maryland School of Medicine, Baltimore 21201, Maryland, USA

## Abstract

When different tasks engage the same region of the cerebral cortex, what do their responses have in common? Cortical geometry shapes the large-scale structure of brain activity^1^, and measurements at rest can predict task responses^2,3^. In five association and visual cortical regions, three tasks preferentially used spatial patterns estimated from that region’s resting connectivity with distant brain systems. This preference persisted after partial sleep deprivation and after removing group-average responses. Within individuals, tasks expressed different combinations of these patterns. With the same resting basis and task-specific covariances, a zero-mean model predicted held-out maps better than a model with a signed mean for each task. After accounting for cortical geometry, frozen resting patterns outperformed spectral controls on emotion and working-memory maps in posterior cingulate and bilateral primary visual cortex in 155 Human Connectome Project participants. In the same task sample, patterns estimated from separate resting-state donors extended this finding to angular, lateral prefrontal and primary motor cortex. Signed combinations of whole-cortex resting patterns in working-memory maps also predicted two cognitive scores in held-out participants. A shared spatial repertoire links stable cortical organization to diverse task responses. Differences in how tasks combine these patterns provide a spatial measure of functional flexibility.

## Introduction

The same cortical region can contribute to behaviours that place very different demands on the brain. During verb generation, for example, the language network was more left-lateralized than the broader network identified at rest^4^. Across cognitive domains, the architecture of functional networks at rest recurs during tasks, and resting measurements predict individual differences in task activation^2,3,5^. These observations connect spontaneous organization to evoked responses at the scale of networks and whole-brain maps. What aspects of spatial organization are shared when several tasks recruit the same region within one of these networks?

Even when two tasks recruit the same region, the spatial distributions of their responses can differ. A group-average map describes the typical spatial response to a task. Individual maps also show how that response varies across people. Under a shared repertoire, tasks preferentially use a common set of spatial patterns, but can emphasize different patterns or give opposite weights to the same one. A task could also favour a particular signed combination. Under that account, the signs and relative weights would recur when different people perform the same task. Regional recruitment is compatible with both predictions because it summarizes over spatial differences within the region.

The shape of the cortical sheet provides a physical basis for such spatial organization. Geometric modes capture much of the smooth, spatially extended structure of spontaneous and evoked activity^1^. These modes describe spatial patterns that follow from the shape of the cortex, from broad fluctuations to more localized variation. They provide a reference for asking what additional information is needed to describe the patterns expressed during a task. Two locations may be close along the cortical sheet and participate in a common large-scale pattern while differing in their functional relationships with the rest of the brain.

Resting connectivity offers a way to characterize those relationships. Connectopic mapping has shown that connectivity profiles can vary systematically within an anatomically defined region^6^. In particular, neighbouring cortical locations can have different relationships with distant brain systems. The spatial arrangement of these relationships may help identify which patterns recur when a region is recruited in different contexts. This leads to an empirical question about the spatial patterns associated with resting connectivity once the organization described by cortical geometry is taken into account.

Studies of neural manifolds show how stable organization can support changes in activity^7^. In motor cortex, the structure of population activity can persist across movements as the activity expressed within it changes^8^. The directions available to neural populations can also shape learning and communication between cortical areas^9,10^. At the scale of human fMRI, a manifold estimated from spontaneous activity has been used to describe responses during naturalistic viewing^11^. In the present setting, each pattern describes how a task-related fMRI signal varies across locations within a region.

Here we ask whether resting connectivity identifies a common repertoire of spatial patterns within association and sensory cortex, how the patterns expressed in individual task responses relate to that repertoire, and whether it accounts for spatial organization beyond the modes of cortical shape. These questions address how a cortical region can participate in different behaviours while retaining a stable spatial organization.

## Results

### Three tasks occupy a shared cortical repertoire

We asked whether distinct tasks draw on the same spatial patterns. We estimated these patterns from resting relationships between five cortical targets and four distant source systems (Figure 1a,b and Supplementary Fig. 1), then measured occupancy, the fraction of a task map’s spatial energy captured by those directions. The maps for faces (n = 69), arrows (n = 61) and hands (n = 62) all occupied the resting-defined subspaces more than 30 controls matched for rank and spatial spectrum (Figure 1c).

**Figure 1.**
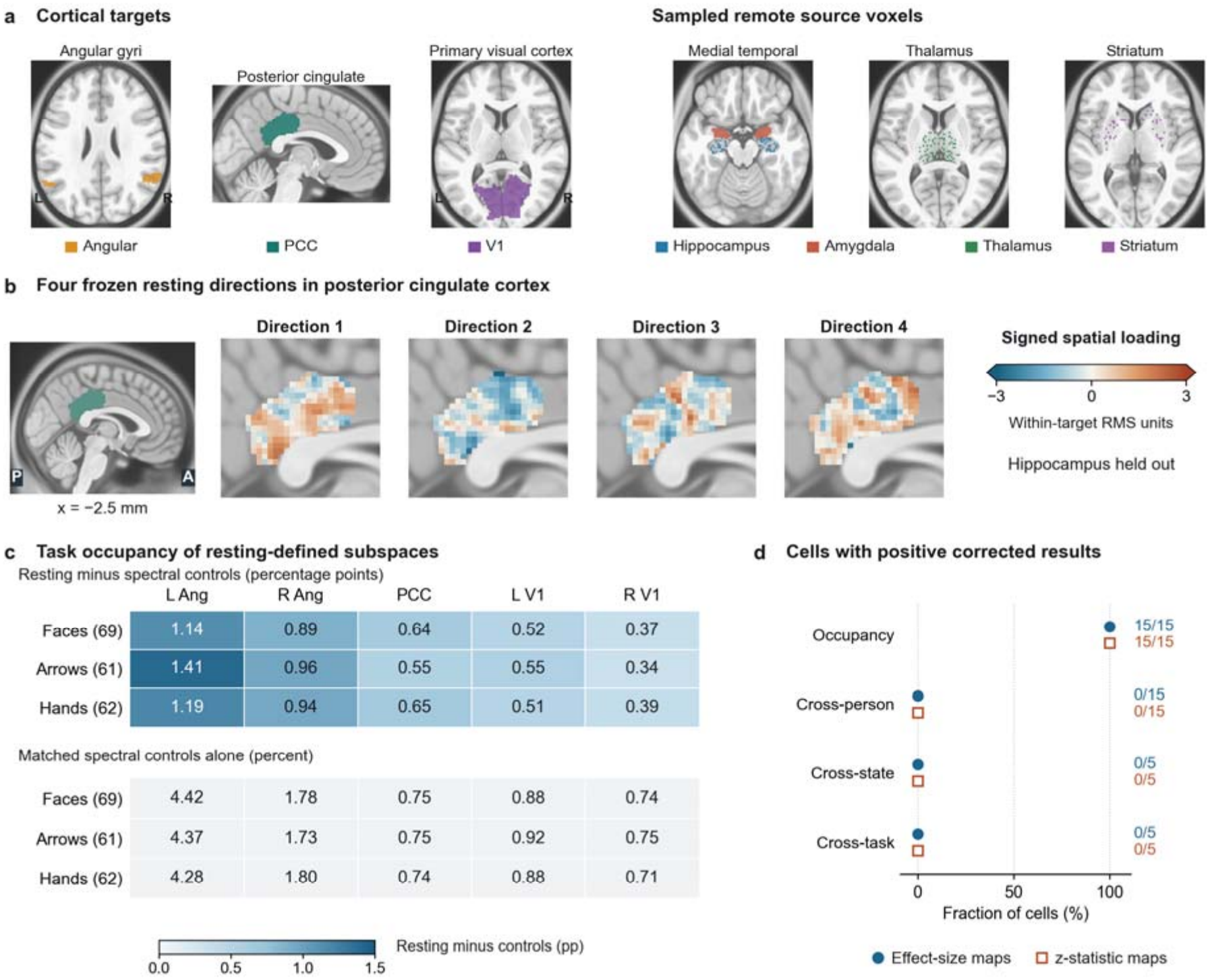
Different tasks occupy a common resting-defined space. a, Frozen cortical targets and sampled remote sources in MNI152NLin2009cAsym. Coloured squares indicate sampled voxels (510 per source across slices). b, The first four archived posterior cingulate directions at x = −2.5 mm, estimated from resting relationships with the amygdala, thalamus and striatum with hippocampus held out. Colours show signed voxel weights in within-target root-mean-square units on a native 2-mm grid (colour scale saturates at ±3). The displayed directions precede participant-specific conditioning. Each direction can be multiplied by −1 without altering the subspace. c, Resting-minus-control occupancy gains (percentage points) and matched-control occupancy (%) for faces (n = 69), arrows (n = 61) and hands (n = 62) effect-size maps. Participant scores average the two states, four source fits and ranks 1, 2, 4, 8 and 16, with 30 matched controls per source–target fit. Mean matched-control occupancy ranged from 0.71% to 4.42% across cells. Target supports differ in size, so the matched-control values in the lower matrix provide the reference for each within-target comparison. d, Fraction of tests in which the resting-minus-spectral contrast was positive and passed false-discovery-rate correction. Direction tests evaluate transfer across people and, within the same person, alignment across sleep states or tasks. Ang, angular gyrus. PCC, posterior cingulate cortex. V1, primary visual cortex.

In effect-size maps, the mean gains ranged from 0.34 to 1.41 percentage points across tasks and regions. In posterior cingulate cortex for the face contrast, resting directions captured 1.39% of task-map energy, compared with 0.75% for matched controls, a gain of 0.64 percentage points. The effects were positive in posterior cingulate, both angular gyri and bilateral primary visual cortex in both map representations. All 30 task-by-region-by-map tests survived their prespecified false-discovery-rate correction (q = 1/100,001, the lower bound imposed by 100,000 sign flips with plus-one correction).

The occupancy preference remained positive after sleep deprivation as well as after rest. Subtracting the task- and state-specific group map, estimated without the participant being scored, retained approximately 96–104% of the original gain. High-coverage analyses also retained the preference (n = 52–62 across cells, all corrected q = 1/100,001).

### Signed responses vary within a shared repertoire

Signed direction depends on the signs and relative sizes of the coefficients. Among the 54 participants with all three tasks, the same task across sleep states showed modest within-person alignment in left angular cortex and left V1, measured by the raw cosine in the resting space. Across people, states and tasks, no positive resting-minus-spectral direction differences passed correction (Figure 1d).

### A flexible repertoire predicts held-out maps

We compared two models in the same resting-defined subspace, with identical task-specific covariances. One centred the distribution of responses at zero. The other centred it on a fitted signed spatial pattern for each task. Two further comparisons used an isotropic model and a mixture over the 30 matched spectral subspaces. We scored each complete conditioned map in six participant-held-out folds (n = 54, Figure 2a).

**Figure 2.**
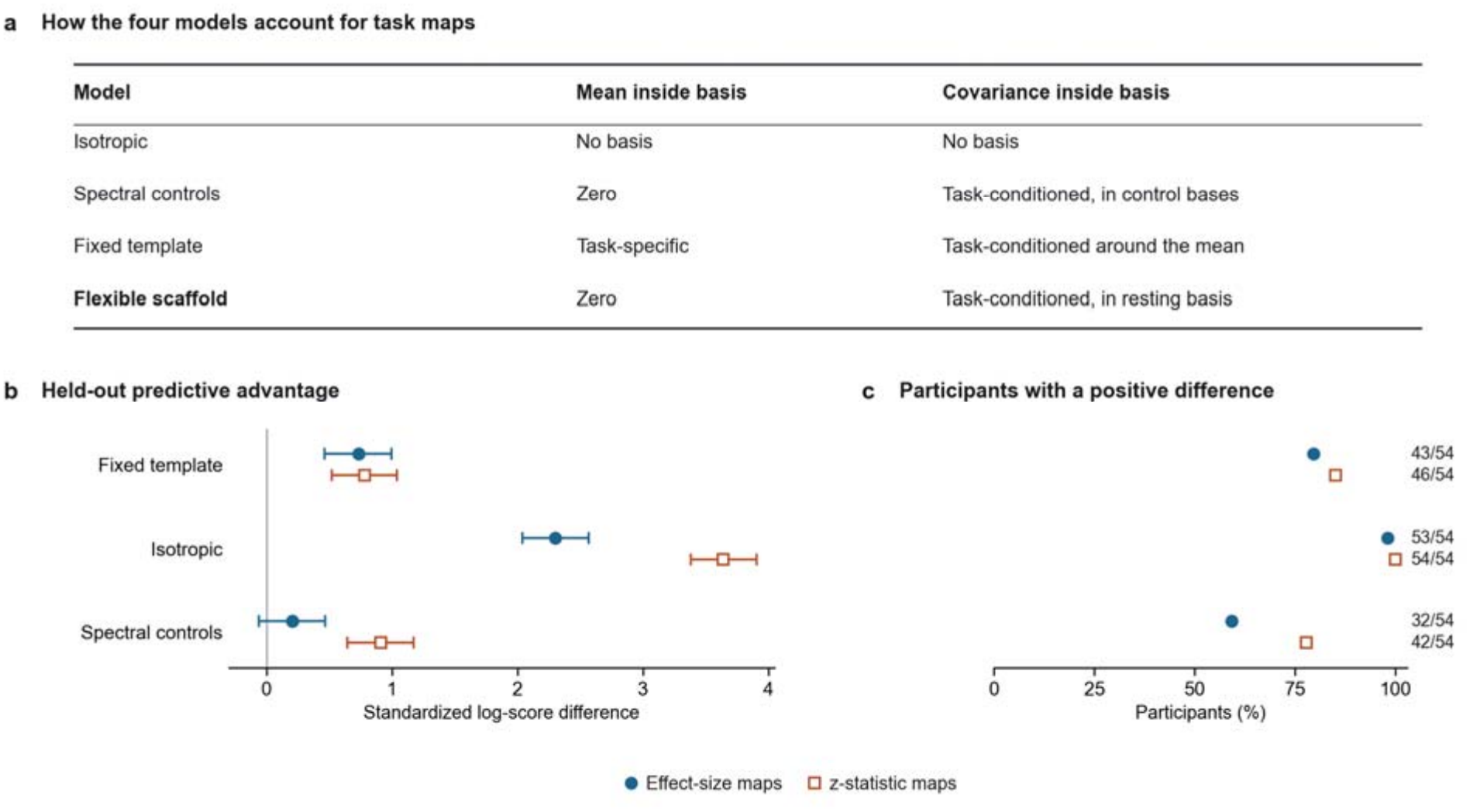
A zero-mean resting model predicts held-out maps. a, Four prespecified models scored on the same complete conditioned target map. The flexible scaffold and fixed-template models use the same resting basis and task-specific covariances. The fixed-template model also includes a signed mean for each task. b, Mean paired difference in held-out log score between the flexible scaffold and each comparator, divided by the participant standard deviation of the paired differences for that comparator and map representation. Bars show 95% participant-bootstrap confidence intervals on the same standardized scale. c, Percentage and count of participants with a positive paired difference (n = 54).

The zero-mean resting model scored higher than the model with a signed mean for each task for effect-size maps (log-score difference per dimension 0.000184, 95% CI 0.000116 to 0.000250, q = 1.50 × 10□□) and z-statistic maps (0.000185, 95% CI 0.000123 to 0.000246, q = 1.00 × 10□□). The differences were positive across all 20 target-by-source cells in both representations (Figure 2b,c). Both representations also favored the flexible model over the isotropic comparator. Against the spectral mixture, the difference was positive with an interval above zero for z maps (0.001706, 95% CI 0.001204 to 0.002193, q = 1.00 × 10□□) and less precisely estimated for effect-size maps (0.000531, 95% CI −0.000154 to 0.001211, q = 0.0691). An expanded comparison of seven models gave different highest-scoring models for the two map representations (Supplementary Note 1 and Supplementary Table 1). In posterior cingulate cortex, resting directions also improved held-out prediction of cross-task map similarity relative to spectral controls, including after conditioning on 48 geometric modes. A shared covariance shape gave slightly lower prediction error than task-specific shapes in this comparison (Supplementary Note 8 and Supplementary Table 7). A sign-alignment check retained the original participant masks and folds. The corrected test decisions were unchanged for all three comparators in both map representations (Supplementary Note 9 and Supplementary Table 8).

### Resting directions predict task structure beyond cortical geometry

We tested how much of the predictive information in resting directions was shared with cortical geometry. In the balanced ds000201 sample, the second block of 16 geometric modes outperformed an equal-rank resting extension after removal of the first geometric block, in posterior cingulate and bilateral V1 for both map representations (Figure 3c). In posterior cingulate, the resting-minus-geometric log-score difference was −0.00447 per residual dimension for effect-size maps (paired 95% CI −0.00572 to −0.00322).

**Figure 3.**
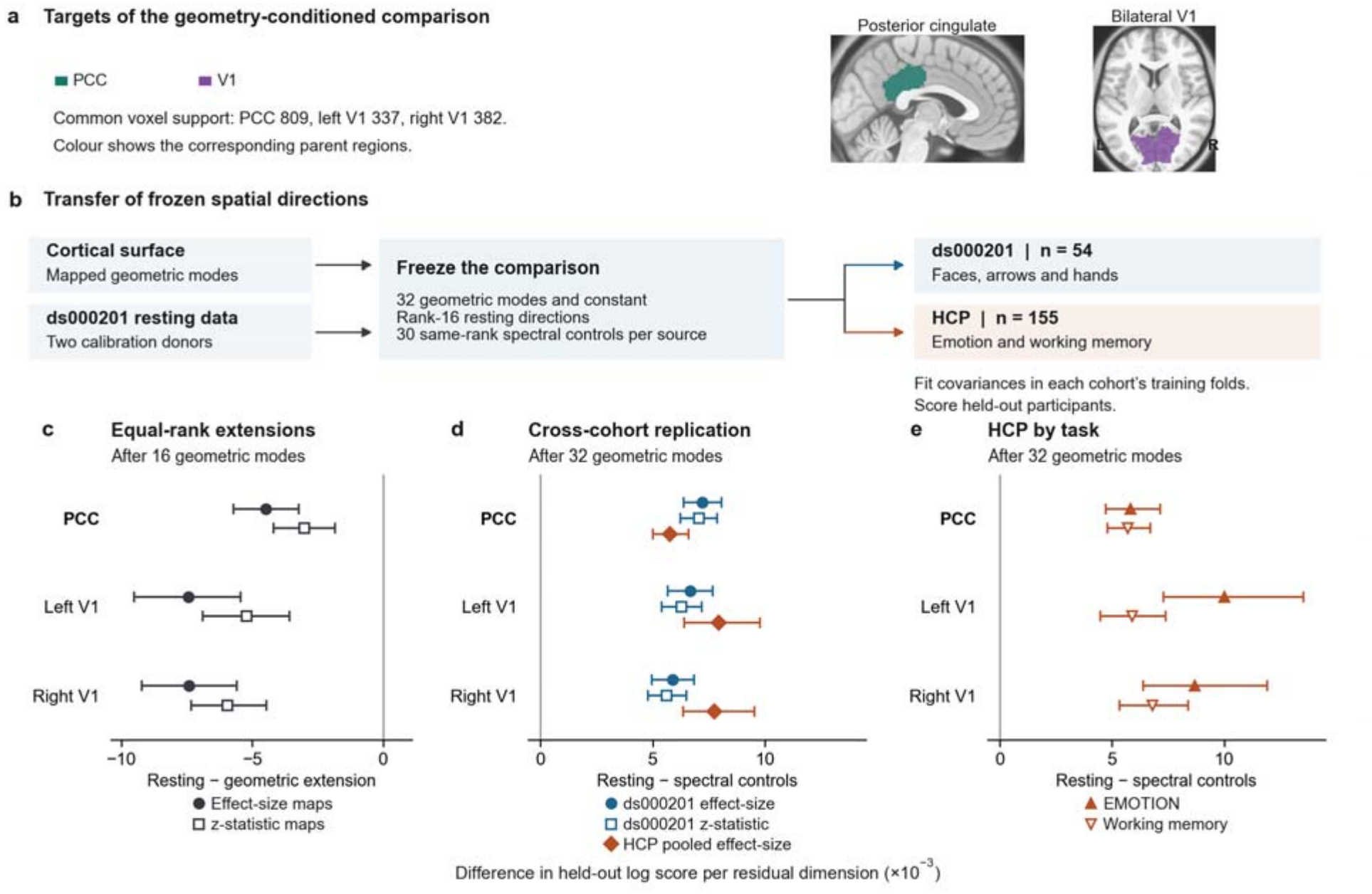
Frozen resting directions predict task structure after geometric conditioning. a, Parent regions on T1-weighted slices and common voxel supports for c–e in PCC (809 voxels), left V1 (337 voxels) and right V1 (382 voxels). b, Resting directions and spectral controls were held fixed across cohorts. Task covariance and residual variance were fitted in training folds. c, Resting minus geometric log score for rank-16 extensions after removing the constant and the first 16 geometric modes in ds000201 (n = 54). d, Resting minus spectral after removing the constant and 32 geometric modes in ds000201 (n = 54, both map representations) and HCP (n = 155, effect-size maps pooled across the two tasks). e, HCP emotion and working-memory estimates. Points are group means of participant-level paired differences per residual dimension. Bars are paired 95% intervals from 20,000 participant bootstrap draws within fixed folds. Supplementary Table 3 reports the separate equal-rank comparison after 48 geometric modes and the spectral-control comparison after additionally conditioning on 16 structural connectome directions. These tests used left V1 (337 voxels) and a left PCC subset (412 voxels). Supplementary Table 5 reports the 48-mode spectral comparison on the original voxel supports.

After conditioning on all 32 geometric modes, resting directions improved prediction over the spectral controls in these three regions and both map representations (Figure 3d). In posterior cingulate, the differences were 0.00720 (paired 95% CI 0.00637 to 0.00806) for effect-size maps and 0.00706 (0.00624 to 0.00787) for z-statistic maps. The resting subspace captured 2.24 percentage points more residual map energy than the controls for effect-size maps (95% CI 2.01 to 2.47).

We transferred the same cortical supports, resting directions and spectral controls to 155 HCP participants with complete emotion and working-memory effect-size maps (Figure 3b,d,e). In posterior cingulate, the pooled log-score gain was 0.00576 per residual dimension (paired 95% CI 0.00501 to 0.00660), with positive estimates in all six folds. Pooled gains in left and right V1 were 0.00796 (0.00641 to 0.00977) and 0.00774 (0.00635 to 0.00953), respectively. The interval for each task-by-region estimate was above zero. A complementary surface analysis of the same HCP participants tested eight regions, comprising six additional targets and two V1 comparison regions, using resting directions from 48 separate HCP donors. After removal of 48 geometric modes, these directions improved prediction over spectral controls in bilateral angular, lateral prefrontal and primary motor cortex (Supplementary Note 5 and Supplementary Fig. 2). On the original PCC and bilateral V1 voxel supports, the gain over spectral controls persisted after removal of 48 geometric modes in both cohorts, including after subtraction of task- and state-specific group means in ds000201 (Supplementary Note 6 and Supplementary Table 5).

### Resting directions after structural conditioning

We asked whether resting directions added predictive information once structural connectivity was included (Supplementary Table 3). After removing 48 geometric modes on the same 337 left V1 voxels, a rank-16 diffusion connectome extension^12^ outperformed a rank-16 resting extension by 0.00601 log-score units per residual dimension (paired 95% CI 0.00454 to 0.00756). We then conditioned both the resting model and its spectral controls on those 16 structural directions. The resting directions still improved held-out prediction by 0.00639 (paired 95% CI 0.00520 to 0.00760), with positive estimates in all six folds. The corresponding gain after geometry conditioning alone was 0.00660 (0.00549 to 0.00775) on the same group-centred task maps. In a complementary analysis of left posterior cingulate cortex, the corresponding resting-minus-spectral difference was 0.01048 (paired 95% CI 0.00912 to 0.01185). The paired interval for the equal-rank comparison after geometric conditioning in left PCC spanned zero (resting minus structural, −0.00067 per residual dimension, paired 95% CI −0.00245 to 0.00115).

### Distributed organization is reproducible at rest

We examined what makes the repertoire identifiable from rest alone. In HCP and ds000201, resting profiles from distant sources identified directions that captured more reproducible energy than the corresponding random-subspace expectation in all five targets (n = 73 per cohort, Figure 4a,c). Local functional connectivity captured strong reliable energy as well (Figure 4b,d). The remote-source result shows that reproducible local structure can be estimated from relationships with distinct distant systems.

**Figure 4.**
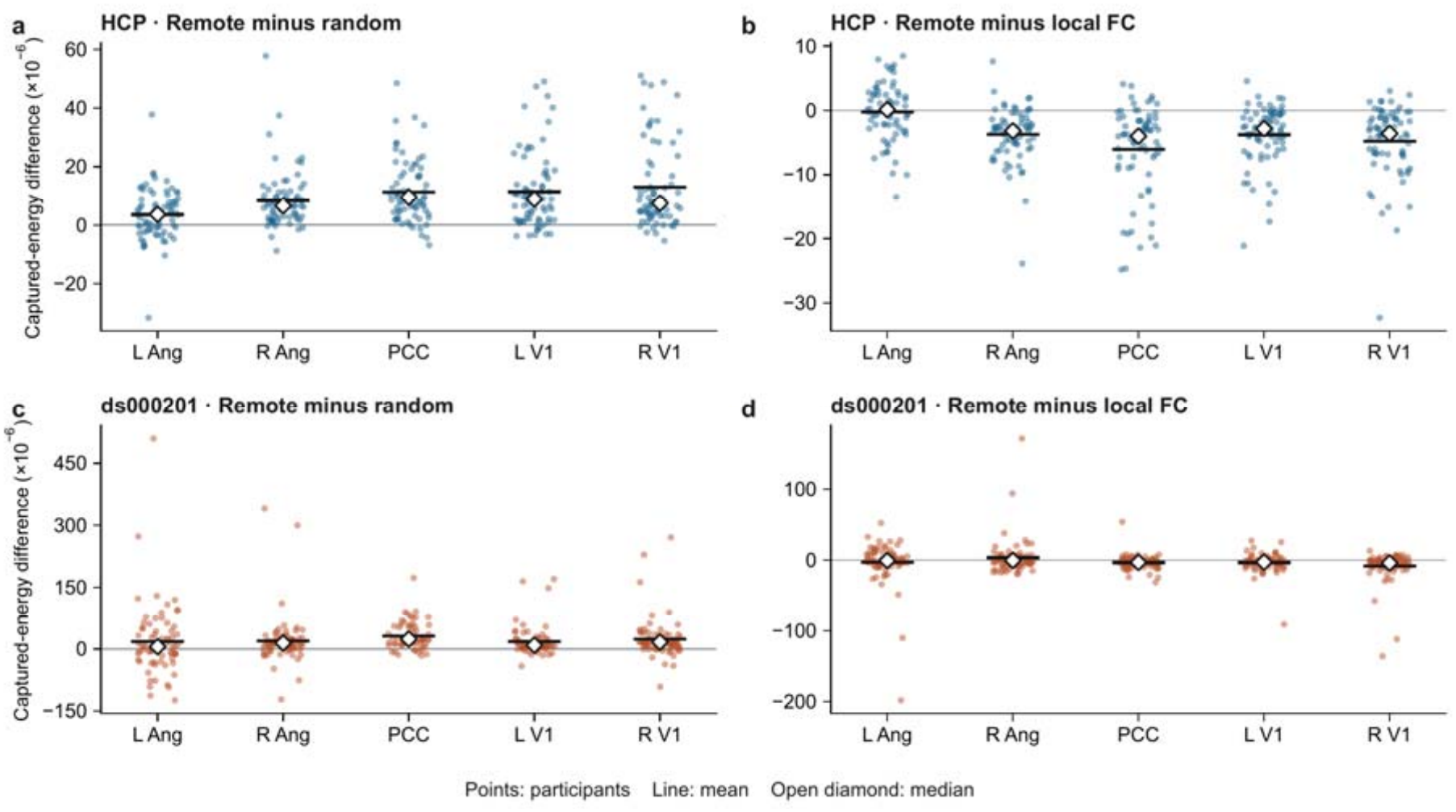
Remote resting relationships capture reproducible cortical organization. a,b, HCP participant contrasts between remote-common and random or local functional connectivity (FC) bases. c,d, Corresponding ds000201 contrasts (n = 73 per cohort). Each point represents a participant and averages four source systems and five fixed ranks. HCP estimates also average the two train–test directions. Lines and open diamonds show means and medians. Scales differ by cohort and comparator.

The remote-minus-random gain had a positive mean across all fixed ranks in both cohorts (Extended Data Fig. 1). Uniform and smooth modes accounted for much of the reliable energy, and a positive remote-source gain was detectable in the remainder (Extended Data Fig. 2). In the same 65 held-out ds000201 participants, the five-target mean gain over the rank-matched random expectation was positive for all four sets of resting donors, ranging from 22.71 × 10□□ to 27.25 × 10□□ (Supplementary Note 2 and Supplementary Table 2).

Surrogates preserving source spectra and source covariance while changing source–target alignment reduced the reliable energy captured by the resting bases. The difference persisted after global-signal regression, with retention ranging from 48% in left V1 to 94% in left angular cortex (Extended Data Fig. 3). In a separate resting-state cohort, the frozen bases showed positive occupancy relative to controls before and after psilocybin. The estimated paired change was −0.041 percentage points (n = 57, P = 0.338, Extended Data Fig. 4).

### Working-memory patterns predict individual cognitive scores

In 91 held-out HCP participants, individual combinations of resting-defined cortical patterns in working-memory maps predicted general cognition and matrix reasoning (Figure 5). Relative to the calibration-mean prediction, held-out R² was 0.117 for the age-adjusted NIH Toolbox Total Cognition Composite and 0.095 for Penn Progressive Matrices. The respective gains over the mean R² of 199 spectrum-matched models were 0.156 (paired 95% CI 0.044 to 0.265) and 0.038 (0.021 to 0.058; Supplementary Note 7 and Supplementary Table 6).

**Figure 5.**
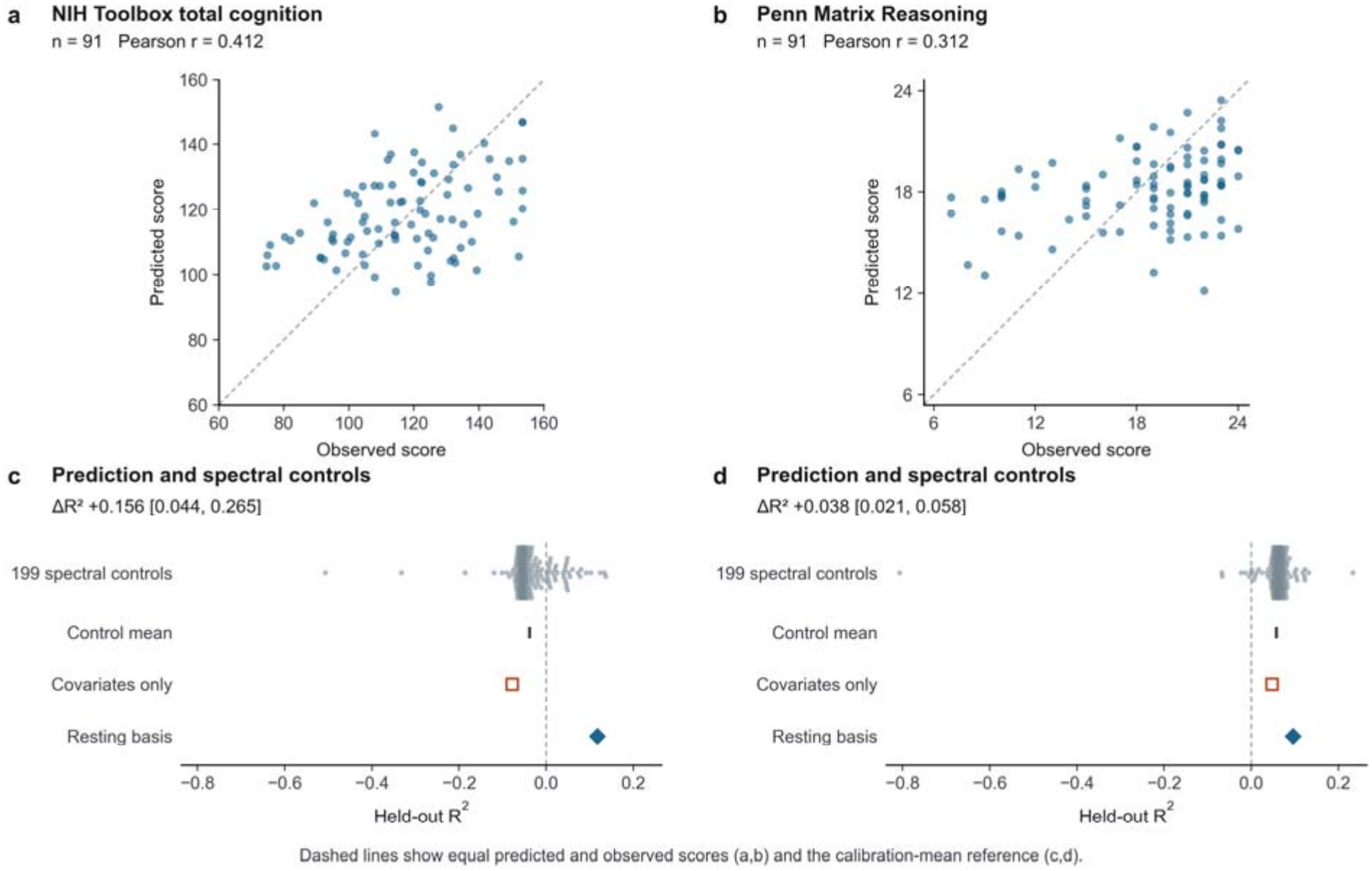
Working-memory patterns predict individual cognitive scores. a,b, Observed and predicted scores in the held-out HCP sample for age-adjusted NIH Toolbox total cognition (a) and Penn Matrix Reasoning (b). Each point is a held-out participant (n = 91 per outcome). Dashed diagonals mark equal observed and predicted scores. c,d, Held-out R² for the two outcomes, respectively. Gray points show the 199 spectrum-matched models. The vertical tick, open square and filled diamond mark the mean of their R² values, the covariates-only model and the resting-basis model, respectively. The dashed vertical line marks the calibration-mean reference (R² = 0). ΔR² is the resting-basis R² minus the mean of the 199 spectrum-matched R² values, with paired 95% confidence intervals conditional on fixed fits.

## Discussion

Different tasks drew on a common spatial repertoire within each of five association and sensory targets. Directions estimated from resting connectivity with distant systems captured more of the task-map energy than spatially matched controls, and the preference persisted after removing the group-average response. Correspondence between spontaneous and evoked activity has been observed in imaging and physiology^2,5,13,14,15^. Resting measures can also predict individual task maps and support models of activity flow between regions^3,16^. The present results locate part of that correspondence within regions, in the set of spatial patterns available across tasks.

Tasks can use a common repertoire while expressing different signed responses. The estimated signed directions transferred weakly across people, while same-task directions recurred modestly across sleep states within individuals in left angular cortex and left V1. In the same resting subspace and with the same task-specific covariances, the zero-mean model predicted complete held-out maps better than the model with a signed mean for each task. The preference for resting directions also appeared in a separate test of cross-task map similarity in posterior cingulate cortex. There, a shared covariance shape captured that summary slightly better than task-specific shapes (Supplementary Note 8). Together, these comparisons locate the recurring organization in a set of spatial patterns whose signed combinations can vary.

The occupancy gains of 0.34–1.41 percentage points quantify the additional task-map energy aligned with resting directions relative to spectrum-matched controls. The repertoire also provides a way to measure differences among individuals performing the same task. In HCP, the signed combinations of whole-cortex resting patterns expressed during working memory predicted general cognition and matrix reasoning in held-out participants.

Geometry helps explain why task maps can share spatial structure^1^. In posterior cingulate and bilateral primary visual cortex, additional geometric modes outperformed an equal-rank resting extension after removing the first block of geometric modes. There was also predictive information in the spatial arrangement of the resting directions after conditioning on 32 geometric modes. Their advantage over spectrum-matched controls transferred to the independent HCP cohort with the spatial supports, directions and controls held fixed. Task-model parameters were fitted within the HCP training folds. Matching rank and spectrum helps distinguish a contribution of the particular spatial arrangement from the ability of a basis to reconstruct smooth patterns in general^17^. The complementary HCP surface analysis recovered the same ordering in association and motor regions. Additional geometric modes predicted more at equal rank, and resting directions improved prediction over spectral controls after those modes were removed (Supplementary Fig. 2).

The structural comparison narrows the anatomical interpretation. Diffusion-derived modes depend on how the connectome is constructed^12^. At equal rank after geometric conditioning, the structural extension performed better in left V1. The corresponding interval for the direct comparison in left posterior cingulate cortex included zero. After removing the structural directions, the resting basis improved prediction over newly matched spectral controls in both regions. This establishes complementary predictive information at the spatial resolution and ranks tested. The molecular-atlas correspondence in left V1 remains exploratory (Supplementary Note 4 and Supplementary Table 4).

Long-range connectivity provides a way to estimate this local organization. The hippocampus, amygdala, thalamus and striatum give anatomically distinct samples of each target’s connectivity. Directions estimated from three sources captured reproducible relationships to the held-out source. Some features of the target’s organization thus recur across different sets of distant relationships. In ds000201, different donor sets retained the resting-energy gain despite limited overlap between their estimated subspaces (Supplementary Table 2). These findings complement work on macroscale connectivity gradients^18^. Chakravarthula et al. showed that the effective dimensionality of intrinsic connectivity predicts how task representations compress and expand between cortical regions^19^. Within the cortical regions we examined, distinct tasks preferentially occupied a common subspace estimated from resting connectivity and expressed different combinations of its spatial patterns.

Neural manifold studies relate a limited repertoire of population patterns to circuit organization^20^. Human intracranial recordings further show that activity in a prefrontal–motor communication subspace predicts context-dependent actions on individual trials^21^. Our measurements describe patterns across voxels in macroscopic BOLD maps. Common input, recurrent interactions and other shared influences could each contribute to the relationships from which those patterns are estimated. The broader distinction between persistent organization and variable expression also has an analogue in visual perception, where global topological properties can recur across changes in local form or motion22,23,24,25,26.

A frozen repertoire can serve as a common reference for comparing states. Task maps preferentially occupied that reference in both rested and sleep-deprived sessions. In a separate paired resting dataset motivated by work on context-dependent drug effects^27^, the frozen directions also showed positive occupancy relative to controls before and after dosing. Those comparisons describe the expression of patterns in a fixed reference. Estimating the repertoire separately in each state would address its stability directly.

Distinct tasks preferentially occupied a common set of spatial patterns estimated from resting connectivity in the association and sensory regions we examined. This preference persisted after subtracting group-average task responses. In direct comparisons with cortical geometry, resting directions also improved prediction of residual task-map structure relative to spectrum-matched controls. Within the shared repertoire, a zero-mean model predicted held-out maps better than a model with the same task-specific covariance and a signed mean for each task.

The distinction between a repertoire and its expression gives functional flexibility a measurable spatial form. The repertoire captures spatial organization shared across tasks within a region, and the signed combinations describe how each response draws on that organization. In a separate whole-cortex analysis, the combinations expressed during working memory predicted individual cognitive scores in held-out participants. Together, these results connect the organization present at rest to the diversity of evoked responses and to individual cognitive differences reflected in those responses.

## Methods

### Study logic and analysis separation

HCP resting scans supported within-participant transfer across five targets. ds000201 resting scans supported cross-participant and cross-session tests. For task validation, we scored effect-size and z-statistic maps with bases frozen from two ds000201 resting donors who contributed no task maps. The PsiConnect analysis applied those bases and controls to paired resting scans.

### Cortical targets and remote source systems

We specified five non-overlapping cortical targets in posterior cingulate, bilateral angular cortex and bilateral V1. The target supports for the resting and task analyses are described below.

Four non-overlapping remote source systems were prespecified: hippocampus, amygdala, thalamus and striatum. Each HCP source was represented by 510 frozen points.

### HCP data and validation cohort

We used FIX-denoised resting-state fMRI from the HCP Young Adult S1200 release^28,29,30,31^. Each participant had four runs: REST1_LR, REST1_RL, REST2_LR, and REST2_RL. Each run contained 1,200 frames acquired at TR=0.72 s and 2-mm isotropic resolution. Data were represented in CIFTI grayordinate space with 91,282 grayordinates. The first four frames of every run were discarded, leaving 1,196 frames.

A set of 24 participants was reserved for measurement development, pilots, and quality checks. The remaining 74 participants were frozen before the final replication. One participant (159946) had only 1,113 frames in REST2_LR and failed the prespecified 1,200-frame input requirement; no analysis-specific repair was introduced. The complete HCP validation cohort therefore comprised 73 participants. All included runs passed finite-value and full-support non-constant-signal checks.

The HCP data were originally collected with informed consent and institutional approvals described by the HCP consortium^28^. The present secondary analysis used de-identified shared data.

### ds000201 replication data

The second dataset was OpenNeuro ds000201, the Stockholm SleepyBrain Project^32,33^. The original randomized crossover study acquired eyes-open resting-state fMRI under normal-sleep and partial-sleep-deprivation conditions. The present work did not test sleep-deprivation effects; it used the two visits as a stringent cross-session setting. State differences between visits can reduce reproducibility and mean that this dataset is not a design-identical replication of HCP.

The available analysis cohort contained 77 participants with two fMRIPrep-processed sessions. The first two participants were frozen as calibration donors, the next two were used only for pilot execution checks, and the remaining 73 formed the validation cohort. For each session, frames 5–173 were retained (169 frames). Confound matrices were taken from fMRIPrep outputs using the prespecified project function, and no GSR was applied in the principal ds000201 analysis. The two calibration participants determined the remote-common and comparison bases; no validation participant contributed to basis estimation. Thus, ds000201 tested cross-participant transfer, whereas HCP tested within-participant cross-day transfer.

### Target and source supports

The HCP resting-energy analysis used five non-overlapping cortical targets: PCC (801 grayordinates), left angular cortex (117), right angular cortex (312), left V1 (691), and right V1 (843). The HCP supports were fixed before final validation and checked against stored hashes. Target supports did not overlap one another. Four remote sources were defined from published subcortical/medial-temporal supports: hippocampus, amygdala, thalamus, and striatum, each represented by 510 points. Every target–source pair was non-overlapping. Corresponding volume-space target and source supports were used in ds000201 with full-coverage and non-constant-signal checks. Because HCP surface/grayordinate and ds000201 volume supports differ, numerical regional effect sizes were not pooled across datasets or interpreted as intrinsic rankings.

### Time-series preprocessing

For the principal HCP analysis, target and source time series were extracted from FIX-denoised CIFTI data after the four-frame discard. Each run was linearly detrended, standardized using the sample standard deviation, and band-pass filtered from 0.009 to 0.08 Hz using nilearn.signal.clean (Nilearn 0.11.1)^34^. No additional confound regression was applied in the principal branch. Processing was performed separately within each run.

For ds000201, BOLD data and fMRIPrep confound tables were aligned after the same four-frame discard. Time series were detrended, sample-standardized, confound-regressed using the frozen project confound model, and filtered from 0.009 to 0.08 Hz with the run-specific repetition time. All preprocessing was performed independently by session.

### Target–source connectivity profiles

Let X□□□□□ⁿ denote the target time series and Z□□□□□□□ the time series for source *s* in run *r*. Columns were centered and standardized within each run. The target–source profile matrix was

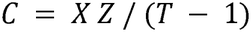

To remove the source-uniform component from every target point, each row was centered across the m = 510 source points:

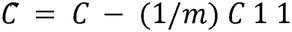

The resulting n × m matrix describes how every target point relates to the spatial distribution within a remote source, rather than to the source mean alone.

### Remote-common bases and held-out-source evaluation

For each participant, target, train–test direction, and held-out source h, the two training runs were averaged. A remote-common target kernel was computed from the three non-held-out sources:

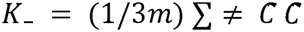

The eigenvectors associated with the largest eigenvalues of the symmetric kernel formed the remote-common basis. Fixed ranks were k□{1, 2, 4, 8, 16}. The held-out source did not contribute to its basis.

HCP directions were REST1→REST2 and REST2→REST1. Within each test day, LR and RL runs supplied two independent profiles, A and B. For an orthonormal basis Q□, captured reliable energy was

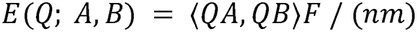

where □·,·□F denotes the Frobenius inner product. This signed cross-run quantity is positive when projected structure reproduces and can be negative when it reverses. Scores were averaged across the two train–test directions and four held-out sources.

### Local-FC and random-subspace comparators

A local-FC basis was estimated from target–target covariance in the training runs and evaluated using the same held-out target–source profiles, ranks, directions, and denominator. It tested whether a basis constructed from local activity captured more reliable target–source structure than the remote-common basis.

The random comparator was the analytic isotropic expectation for a rank-k subspace in the relevant target space. Before spatial conditioning, the expectation scaled the full-space cross-product by k/n. After removal of a uniform direction and 16 spatial modes, it used the residual dimension n − 17. This analytic expectation avoided selecting favorable random draws and matched the tested rank.

### Uniform and fixed spatial decomposition

For each target, the uniform direction was u = 1/√n. Pairwise Euclidean distances among target coordinates defined a fixed Gaussian kernel

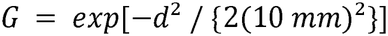

The kernel was double-centered, and its first 16 orthonormal eigenvectors formed the smooth spatial basis S. The width (10 mm) and dimensionality (16) were fixed before final validation. The matrix H = [u, S] contained 17 orthonormal directions. A null-space basis V for H projected target–source profiles into the residual target space:

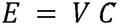

Full reliable energy was partitioned exactly into uniform, spatial-16, and residual components, with numerical reconstruction error required to be <10−10. The remote-common, local-FC, and random-subspace analyses were then repeated in the residual space without restandardizing projected coordinates. The original n × m denominator was retained to preserve comparability across components.

### Cross-participant transfer in ds000201

For ds000201, the two calibration participants’ two sessions were used to estimate fixed remote-common and local-FC bases for each target, held-out source, and rank. These bases were then applied without refitting to each of the 73 validation participants. Captured reliable energy was the signed cross-session product between the normal-sleep and partial-sleep-deprivation visits. Because this design tests cross-person and cross-state transfer, its magnitudes were summarized separately from HCP. Directional agreement across targets, fixed ranks, and participant-level signs was the relevant replication criterion. A separate donor sensitivity analysis applied alternative bases to a common held-out subset (Supplementary Note 2).

### Common-phase timing null

To determine whether residual organization required intact source–target timing, we constructed 19 surrogate source ensembles per HCP participant. For each surrogate, one random Fourier phase operator was generated and applied identically to all four sources and all four runs. The zero and Nyquist components were left unchanged. Applying the same operator across source variables and runs preserved each source spectrum and source–source within- and cross-run second moments, while changing the temporal alignment between the complete source ensemble and the unchanged target data35,36,37.

### Global-signal-regression sensitivity analysis

We repeated scoring after whole-grayordinate global signal regression (Supplementary Methods).

### Aggregation, robustness, and software auditing

Analyses used Python, NumPy, SciPy, pandas, NiBabel, and Nilearn^34^. ds000201 preprocessing derivatives were produced with fMRIPrep^38^, and the dataset follows BIDS^39^. The held-out model-comparison jobs used SingularityCE 4.4.1 with an fMRIPrep 25.2.5 SIF image.

We aggregated at participant level. Supplementary Methods specify aggregation and archive checks.

### Independent task data and first-level maps

Task validation used the paired rested and sleep-deprived sessions in OpenNeuro ds000201^32,33^. Frozen quality-control rules identified primary paired samples for faces, arrows and hands. First-level GLMs passed a technical audit of 431 primary runs, including readable output images, full-rank design matrices, finite unit-scaled condition numbers, modeled events and recorded nuisance removal. The primary task samples were faces n=69, arrows n=61 and hands n=62. Fifty-four participants had complete paired observations for all three tasks and formed the balanced cross-task analysis. Both effect-size and z-statistic maps were analyzed; robust conclusions required concordance across these two representations.

For each participant, task and session, the two map representations were sampled on the fixed cortical target supports before projection. Coverage was recorded separately for every map-target pair. Neither task contrasts, sleep-condition differences nor behavioral outcomes were used to fit the two-donor ds000201 resting bases, choose ranks or select spatial-spectral controls.

### Psilocybin altered-state dataset

We transferred the frozen scaffold to paired pre-dose and post-dose resting maps from 57 PsiConnect participants^40,41^. Supplementary Methods describe preprocessing and paired inference.

### Outcome-blind spatial-spectral matched controls

For each source-target pair, we selected 30 subspaces from a frozen bank using geometry and resting-basis spectral properties. Task maps, behavioural variables, sleep-condition contrasts and task scores were withheld from selection. The v5 bank passed its prespecified checks and its checksum was verified downstream.

Empirical and candidate bases had the same rank and were orthonormalized on the same support. Selection minimized the mismatch in spatial-frequency distribution and conditional roughness after applying the same uniform and fixed-spatial projection to both sets of bases.

### Subspace-occupancy endpoint

For each participant, session, task, target, source and rank, the task map was projected into the empirical remote-defined basis and into each matched control. The principal score was the fraction of task-map energy captured by the subspace. Participant-level values were aggregated across the prespecified source, direction and rank dimensions. The primary contrast was empirical remote occupancy minus the mean occupancy of the 30 controls, averaged across paired states. Restricted control-tail counts were descriptive because 30 controls give a minimum plus-one tail probability of 1/31; population inference instead used participant-level sign flips.

For an orthonormal basis Q and task map y, occupancy was defined as ||Q^T y||^2 / ||y||^2. It is therefore invariant to the arbitrary sign of individual basis vectors. Source-level scores were aggregated only after scoring according to the frozen endpoint, and paired states were then averaged for the primary mean-state test or differenced for the secondary deprivation contrast. This ordering preserves the distinction between membership in a subspace and the signed direction expressed within it.

### Direction-transfer and rotation analyses

Occupancy does not depend on the signs of basis coefficients. To test whether signed expression itself generalized, task directions were fitted in one participant fold and evaluated in the held-out fold, with the same empirical-versus-control comparison. A separate within-person analysis in the balanced n=54 cohort compared same-task directions across rested and deprived states and different-task directions within state. Rank 16 and the analysis cells were frozen before the final rotation summaries.

### Minimal generative scaffold models

Four Gaussian predictive models were fitted to the balanced 54-participant, three-task sample. All models scored the same full conditioned target map and included a task-specific isotropic residual variance outside the candidate rank-16 subspace. The isotropic model contained no preferred basis. The spatial-spectral model was a log mixture of the same flexible covariance model evaluated in each of 30 frozen matched-control bases. The fixed-template model estimated a task-specific signed coefficient mean within the empirical resting basis. The flexible-scaffold model fixed the coefficient mean at zero and estimated a task-conditioned coefficient covariance with prespecified shrinkage of 0.20. The resting models used identical task-specific covariances. The comparison tested whether a fixed signed mean for each task improved prediction of held-out maps.

Evaluation used six participant folds; each participant was scored by parameters estimated from the other folds. Predictive accuracy was the Gaussian log density of the complete target map, divided by the number of target dimensions so that regions of unequal size remained comparable. Participant-mean flexible-minus-comparator contrasts were tested with 100,000 one-sided sign flips, with Benjamini-Hochberg correction across the three prespecified comparators separately for each map metric. Ninety-five-percent confidence intervals used 20,000 participant bootstrap draws.

### Direct comparison with cortical surface geometry

We used the low-order Laplace–Beltrami eigenmodes computed on each HCP S1200 32k cortical surface. Modes were mapped through the atlas cortical ribbon to MNI152NLin6Asym and resampled with the frozen ANTs transformation to the ds000201 MNI152NLin2009cAsym grid. We normalized mapped modes by the ribbon coverage weight and used hemisphere-specific coverage weights for bilateral PCC. For each target, we intersected its fixed support with voxels showing at least 0.5 total mapped ribbon weight and present in all 324 task-run masks. This retained 809 of 1,561 PCC voxels, 337 of 1,300 left V1 voxels and 382 of 1,674 right V1 voxels. The ds000201 left and right angular targets contained 202 and 649 voxels before intersection, yielding 41 and 98 common voxels. The first 16 mapped geometric columns had rank 15 in each angular target at a relative singular-value threshold of 10. This rank criterion limited the volume-based comparisons to PCC and bilateral V1.

Geometric directions were ordered by eigenmode index, with 16 modes per block from the corresponding hemisphere for V1 and eight per hemisphere for PCC. We orthonormalized the constant and first geometric block on each common support, then projected the next geometric block and the frozen resting basis for each of the four source families into the orthogonal complement. The first comparison used rank-16 extensions from each basis. For the second, we conditioned on the constant and both geometric blocks and orthonormalized the remaining resting directions at rank 16. We constructed 30 same-rank controls per source by sign-flipping coefficients along the axes of the 10-mm Gaussian distance kernel projected into the geometric complement. Each spectral-axis sign was shared across all 16 columns to preserve both power and cross-column products. We also evaluated an isotropic model on the same residual support.

We used the original six round-robin participant folds of nine. Both visits of each participant remained in one fold. Within each training set, for each task and map representation we estimated zero-mean Gaussian models with 0.20 covariance shrinkage toward an isotropic scale inside each rank-16 basis and fitted isotropic variance outside it. We divided held-out log densities of the full residual maps by the residual dimensionality and combined the 30 normalized control log scores with an equal-weight log-mean-exp. We pooled visits, tasks and source families within participant, weighted participants equally and used 20,000 paired bootstrap draws stratified by the original folds, conditional on the fitted models.

### Independent HCP replication of the geometry-conditioned comparison

We reused archived HCP S1200 LR and RL volumetric effect-size maps for fearful minus neutral faces (EMOTION) and the equal-weight mean of four category-specific 2-back minus 0-back contrasts (WM). Of the eligible 176 and 168 participants, respectively, 155 completed both tasks. On the ds000201 MNI152NLin2009cAsym grid, all four maps per participant covered the original PCC and bilateral V1 voxels.

We reused the constant, 32 geometric directions, rank-16 resting directions and 30 matched controls per source from the ds000201 analysis. The two resting donors were independent of the HCP score sample. We assigned sorted HCP identifiers round-robin to six folds of 25–26 participants, keeping each participant’s maps together. We estimated task covariances and residual variances within each HCP training set with spatial bases fixed. The primary endpoint was the paired resting-minus-spectral log-score difference per residual dimension in PCC, averaged within participant across runs, tasks and four source families. We applied the same folds and 20,000 fold-stratified paired bootstrap draws to all estimates, conditional on the fitted HCP models.

In the same six HCP folds, we tested rank-16 resting directions estimated from 48 separate HCP donors in eight atlas-defined surface regions using archived real-timing task maps. These atlas-defined supports included 882 left and 739 right angular surface vertices. Supplementary Note 5 describes the regional supports and the two geometry-conditioned comparisons. On the original volume supports, we extended conditioning to 48 modes and used the same rank-16 resting extensions and 30 newly matched controls per source in both cohorts. In ds000201, we also scored maps centred on task-by-state means estimated in the training folds (Supplementary Note 6).

### Structural connectome conditioning

We extended geometric conditioning from 32 to 48 mapped modes on the original 337 left V1 voxels before adding the 16 diffusion-connectome directions. Comparisons used the constant and the 48 geometric modes as a common baseline. We also projected out the structural directions and matched rank-16 spectral controls in that residual space. All scores used group-centred effect-size maps and the original ds000201 participant folds (Supplementary Note 3). The left PCC analysis repeated these comparisons on 412 common left-hemisphere voxels, using 48 left-hemisphere geometric directions and regenerating controls on that support.

### HCP prediction of cognitive scores

Working memory had the most stable cross-run cortical occupancy gain among the seven contrasts screened in the calibration participants. We projected geometry-conditioned HCP working-memory maps onto frozen whole-cortex resting and spectral directions. Ridge models were trained on 61 participants and evaluated on 91 held-out participants with complete scores and covariates for each endpoint (Supplementary Note 7).

### Sensitivity analyses

Supplementary Methods describe the coverage threshold, group-pattern subtraction and variance decomposition.

### Statistical inference

Participant-level tests used 100,000 sign flips. Benjamini-Hochberg correction families were declared per analysis. For the faces occupancy analysis, correction was across five regions separately for each map metric and endpoint. The arrows-hands multitask analysis corrected across ten task-region cells separately by metric and endpoint. Direction transfer corrected across 15 task-region cells. Rotation analyses corrected across their ten endpoint-region cells separately by metric and measure. Exact sample sizes accompany each result because coverage restrictions and balanced-task requirements changed denominators.

### Reproducibility and independent review

Supplementary Methods describe the independent checks of the score and provenance archives.

## Data availability

HCP Young Adult S1200 data are available through the Human Connectome Project under its data-use terms (https://www.humanconnectome.org/). Sleep-deprivation data are available through OpenNeuro ds000201 v1.0.3 (doi:10.18112/openneuro.ds000201.v1.0.3). PsiConnect data are available through OpenNeuro ds006110 v1.2.1 (doi:10.18112/openneuro.ds006110.v1.2.1). The public structural eigenmodes are available from https://github.com/sina-mansour/brain_eigenmodes. The molecular annotations and alignment coordinates are available from https://github.com/netneurolab/neuromaps.

## Extended Data

**Extended Data Fig. 1.**
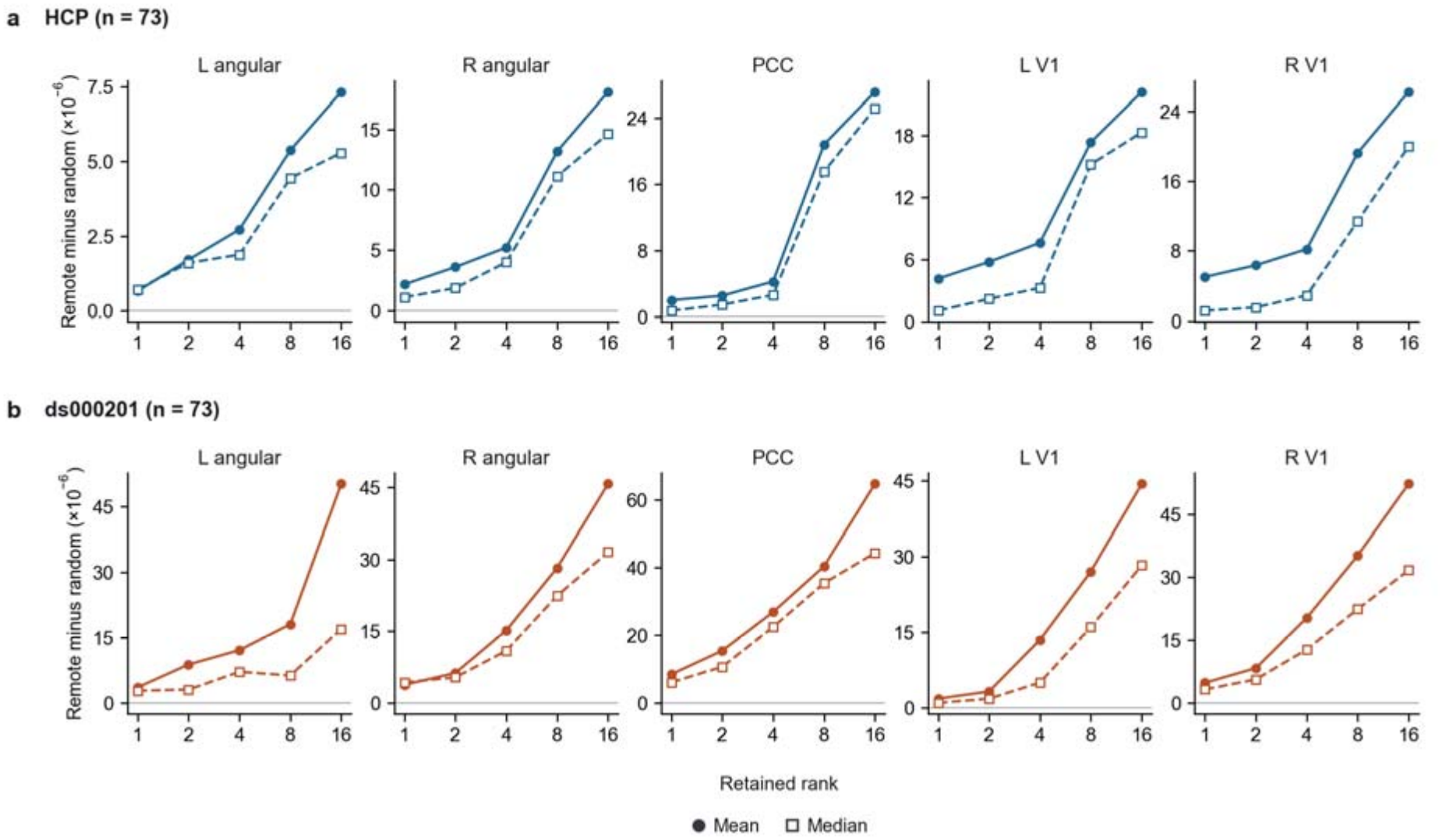
Remote residual organization across fixed ranks and acquisition settings. Mean (filled circles) and median (open squares) remote-minus-random reliable energy at ranks 1, 2, 4, 8 and 16 for each target in HCP (a) and ds000201 (b), n = 73 per cohort. Vertical scales vary by panel. Ranks were fixed before the final summaries.

**Extended Data Fig. 2.**
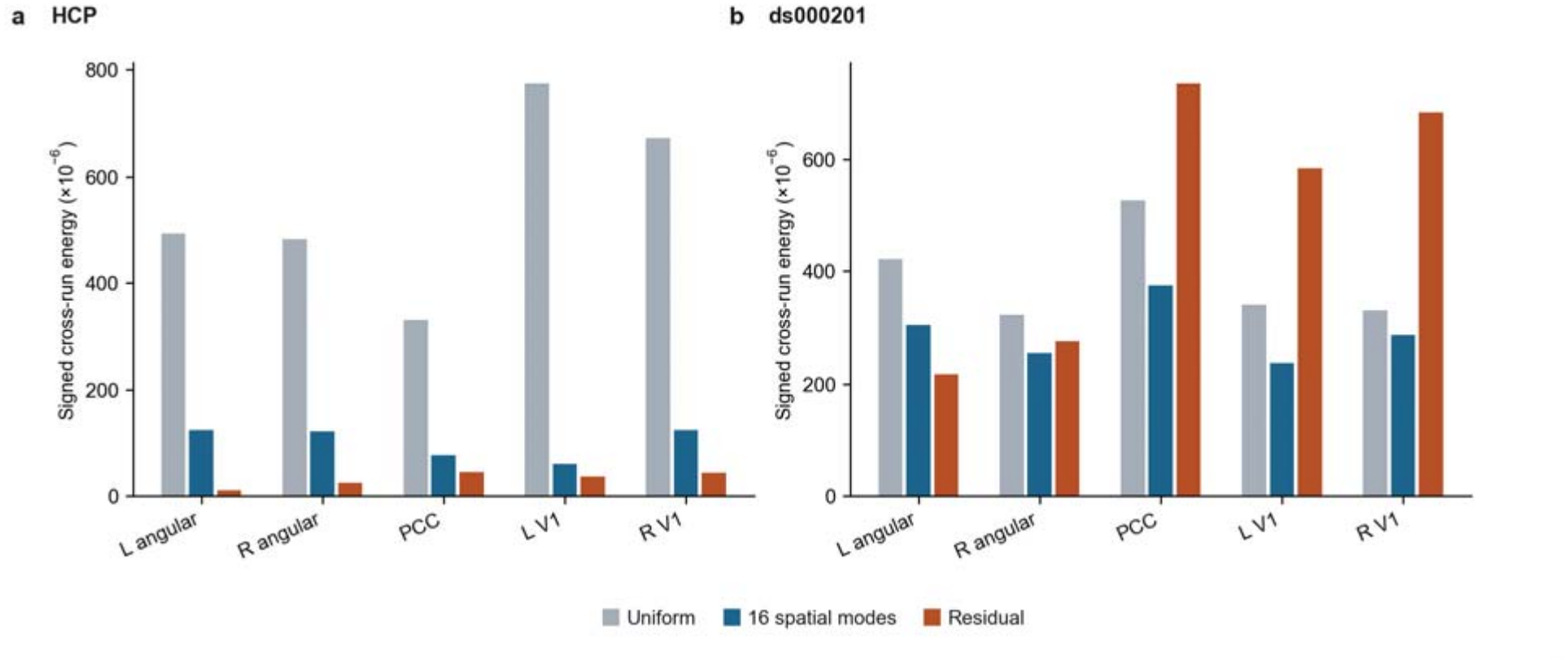
Uniform and smooth spatial components account for part of the reproducible energy. Signed cross-run energy is partitioned into the uniform component, 16 fixed spatial directions and the orthogonal residual for each target in HCP (a) and ds000201 (b). The three components sum to the full endpoint by construction.

**Extended Data Fig. 3.**
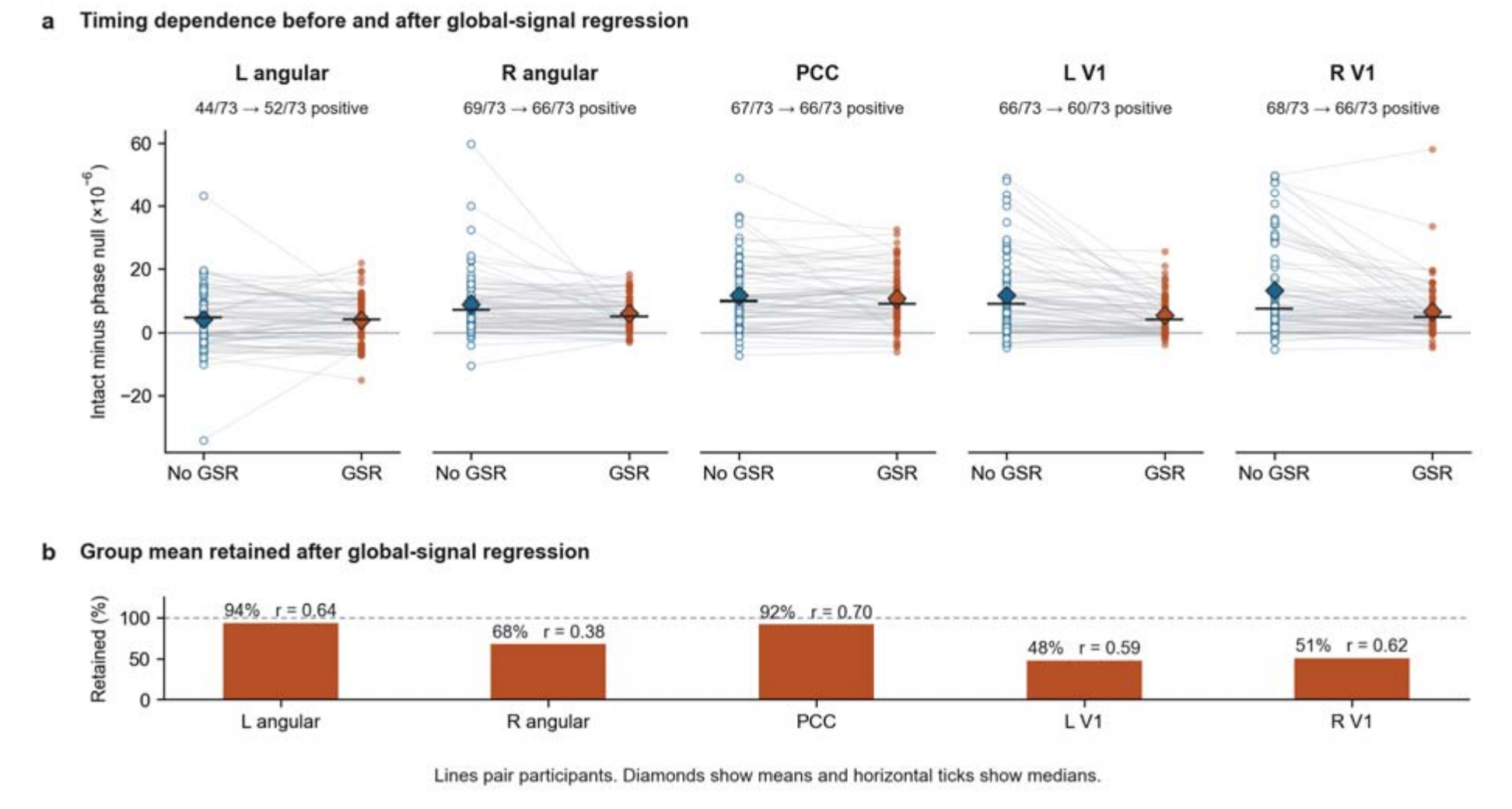
Remote residual organization depends on intact timing and survives global-signal regression. a, Participant-level differences in reliable energy between intact source–target alignment and common-phase Fourier surrogates, before and after global-signal regression (GSR; n = 73). The surrogates preserve source spectra and within- and cross-source second moments. Lines pair participants. Diamonds and horizontal ticks mark the mean and median. Counts show the number of participants with a positive difference. b, The group mean after GSR as a percentage of the group mean before GSR. r denotes the correlation of participant differences across the two pipelines.

**Extended Data Fig. 4.**
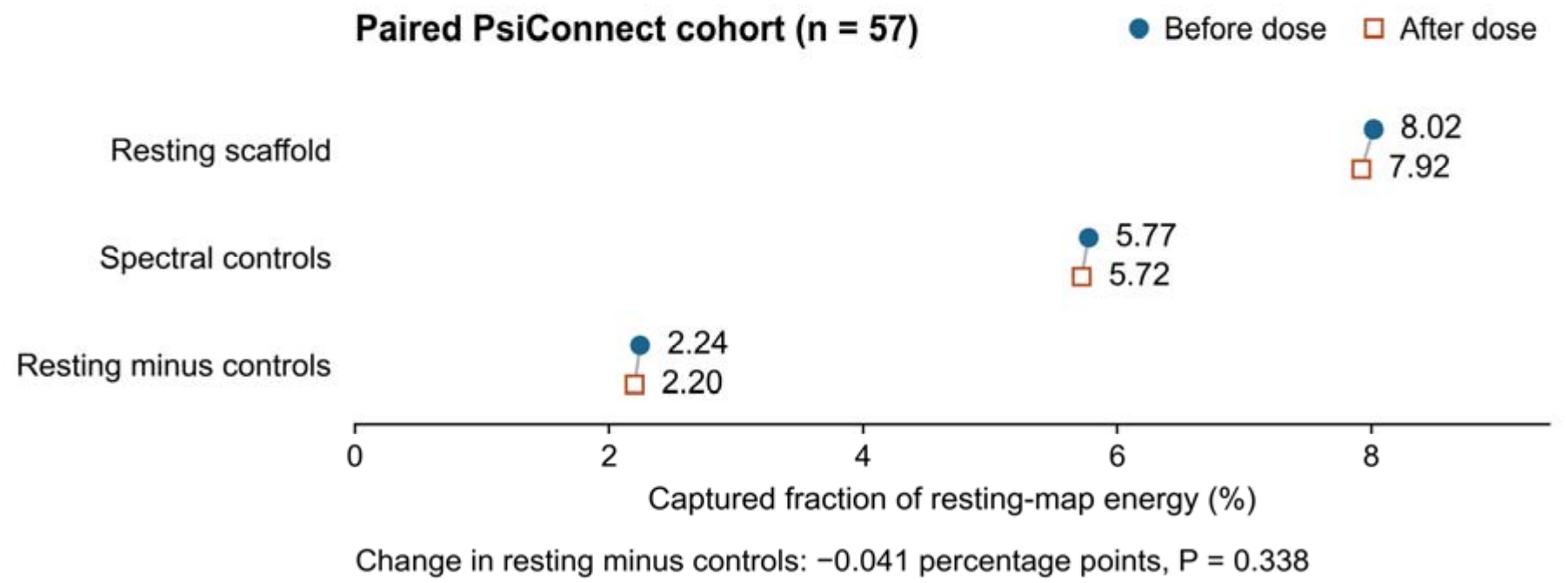
Resting occupancy of the frozen scaffold before and after psilocybin. The five empirical rank-16 bases and their frozen spatial-spectral controls were applied to 57 paired resting scans. Points show group means as percentages of resting-map energy in the paired sample. Lines connect the two time-point means for each measure. The paired pre-to-post change in resting-minus-control occupancy was −0.041 percentage points (P = 0.338).

