## Supplementary for "A resting-state repertoire for diverse cortical task responses"

### Supplementary Note 1 Expanded seven-model comparison

We compared seven Gaussian models on identical conditioned task maps in six participant-held-out folds (n = 54). A task-specific mean with isotropic coefficient variance gave the highest average log score per dimension for effect-size maps (−4.994325). A zero-mean model with covariance shared across tasks gave the highest for z maps (−1.409593). Mean-score rankings are descriptive.

Five models used the rank-16 resting basis: (i) a task mean with isotropic coefficient variance, (ii) zero mean with shared covariance, (iii) zero mean with task-specific covariance, (iv) a task mean with shared within-task covariance, and (v) a task mean with task-specific covariance. The other models were full-space isotropic and an equal mixture of model (iii) in 30 spectral control bases. The models with a basis fitted task-specific isotropic variance outside it. Structured covariances used 0.20 shrinkage toward scaled identity. The shared within-task estimate pooled residuals using N minus the number of tasks degrees of freedom.

The task-mean model with shared within-task covariance differed from the spectral mixture by −0.000427 for effect-size maps (95% CI −0.001150 to 0.000265) and 0.002081 for z maps (95% CI 0.001584 to 0.002571). Follow-up comparisons with this reference used paired participant differences, 20,000 bootstrap draws and 100,000 one-sided sign flips, with Benjamini–Hochberg correction for six comparisons separately by map representation.

Supplementary Table 1 | Seven predictive models scored on the same held-out conditioned task maps (n = 54, six folds). Values are mean log scores per target dimension. Higher scores indicate better prediction. Bold type identifies the highest observed score for each map representation.

| **Model** | **Effect-size maps** | **z-statistic maps** |
| --- | --- | --- |
| Full-space isotropic | −5.048782 | −1.419562 |
| Task mean + isotropic coefficient variance | **−4.994325** | −1.409709 |
| Zero mean + shared covariance | −4.995653 | **−1.409593** |
| Zero mean + task-specific covariance | −4.994892 | −1.410151 |
| Task mean + shared residual covariance | −4.995850 | −1.409776 |
| Task mean + task-specific covariance | −4.995076 | −1.410336 |
| Spatial-spectral control mixture | −4.995423 | −1.411857 |

### Supplementary Note 2 Donor sensitivity of the ds000201 resting replication

We compared four calibration sets on a common evaluation sample. Eight of the 73 original validation participants were selected using a fixed random seed (269161) and reserved for donor expansion. The other 65 participants were held out from all four fits. The original pair was 9001 and 9002. The replacement pair was 9055 and 9064. The five-person set combined both pairs with 9092. The ten-person set added 9079, 9076, 9086, 9036 and 9017. The same two visits contributed equally within each donor. The analysis retained the original supports, spatial conditioning, source holdouts and ranks of 1, 2, 4, 8 and 16. We reproduced the archived original-pair scores in the common holdout.

The endpoint was captured cross-visit reliable energy minus the rank-matched random-subspace expectation. Regional results average over sources and fixed ranks. The overall summary weights the five targets equally. Confidence intervals use 20,000 bootstrap samples of the 65 evaluation participants, paired across bases and conditional on the four selected donor sets. Subspace overlap is the mean squared cosine of the principal angles, ranging from zero for orthogonal spaces to one for identical spaces. The table reports the median and range across the 20 target-by-source cells at rank 16.

Supplementary Table 2 | Donor sensitivity in 65 held-out participants. Energy values are in units of 10⁻⁶. Brackets show 95% bootstrap intervals for energy and the observed range for overlap.

| **Outcome** | **Original 2** | **Replacement 2** | **Expanded 5** | **Expanded 10** |
| --- | --- | --- | --- | --- |
| Mean across targets | 23.22 [13.99, 34.68] | 22.71 [11.57, 38.19] | 27.25 [16.09, 41.52] | 24.41 [11.30, 42.88] |
| Paired difference from original | Reference | −0.51 [−5.33, 5.70] | 4.03 [0.59, 8.12] | 1.19 [−4.40, 9.42] |
| Posterior cingulate | 30.29 [23.19, 38.21] | 25.15 [18.12, 32.82] | 37.37 [28.82, 47.18] | 21.62 [15.57, 28.11] |
| Left angular | 21.63 [2.44, 44.20] | 37.77 [5.03, 83.04] | 33.67 [3.04, 72.28] | 40.91 [3.01, 93.11] |
| Right angular | 22.97 [10.07, 38.99] | 19.11 [10.11, 28.86] | 22.11 [10.82, 34.68] | 19.49 [8.07, 34.02] |
| Left V1 | 18.25 [10.29, 27.68] | 13.28 [4.98, 23.29] | 16.33 [9.15, 24.32] | 15.82 [9.33, 22.96] |
| Right V1 | 22.95 [11.65, 36.17] | 18.26 [8.97, 31.73] | 26.78 [13.38, 42.96] | 24.23 [10.98, 43.94] |
| Rank-16 overlap | 1.00 | 0.10 [0.06, 0.36] | 0.47 [0.40, 0.61] | 0.21 [0.18, 0.46] |

With both original donors replaced, the mean gain was 22.71 × 10⁻⁶ and the paired difference from the original was −0.51 × 10⁻⁶ (95% CI −5.33 to 5.70 × 10⁻⁶). The ten-donor set yielded a smaller posterior cingulate gain than the original set (paired difference −8.67 × 10⁻⁶, 95% CI −14.17 to −3.38 × 10⁻⁶), while its gain over random expectation remained positive. The task occupancy analysis used the original two-donor ds000201 resting basis.

### Supplementary Note 3 Structural conditioning in left V1 and left PCC

The public group connectome modes were derived from HCP diffusion tractography^1^. We used columns 2–17 of the public eigenmode matrix (repository commit 8e94322a4ece) after verifying fsLR 32k vertex order against the CIFTI and S1200 mesh. Ribbon-constrained mapping and the frozen transform to MNI152NLin2009cAsym preserved all 337 left V1 voxels at the 50% coverage threshold. In each region, we projected out the constant and 48 geometric modes, then removed 16 orthogonalized structural directions in the second analysis. We used 30 sign-randomized rank-16 controls per source, preserving power in the residual 10-mm spatial-kernel spectrum.

In the frozen 809-voxel PCC mask, 412 of 417 left-hemisphere voxels (MNI x < 0) passed the 50% coverage thresholds for the cortical ribbon and mapped structural basis. On this support, we orthogonalized successive blocks of 16 left-hemisphere geometric modes. All four resting bases retained rank 16 after conditioning. Controls were matched anew in each residual space. We fixed the support, bases and controls before scoring task maps.

Both regions used the same 54 participants and six nine-person folds, keeping both visits together. Training participants supplied task-by-state means for centring held-out maps and task-specific covariance and residual variance. We normalized Gaussian log scores by residual dimension, took the log-mean-exp of the 30 control scores per source, then averaged over sources, tasks and states within participant. Paired 95% intervals use 20,000 within-fold participant bootstrap draws conditional on the fitted models.

At equal rank after geometric conditioning, structural modes scored higher than resting modes in left V1. The paired interval for this comparison in left PCC included zero. After conditioning on both mode sets, resting directions improved prediction over spectral controls in both regions.

Supplementary Table 3 | Structural conditioning in left V1 and left PCC. Values are held-out log-score differences per residual dimension [paired 95% CI] for group-centred effect-size maps. Conditioning included 48 geometric modes, or 48 geometric and 16 structural modes.

| **Conditioning** | **Comparison** | **Left V1 (337 voxels)** | **Left PCC (412 voxels)** |
| --- | --- | --- | --- |
| 48 modes | Structural − isotropic | +0.01277 [+0.01089, +0.01469] | +0.01624 [+0.01468, +0.01783] |
| 48 modes | Resting − structural | −0.00601 [−0.00756, −0.00454] | −0.00067 [−0.00245, +0.00115] |
| 48 modes | Resting − spectral | +0.00660 [+0.00549, +0.00775] | +0.01229 [+0.01077, +0.01384] |
| 64 modes | Resting − isotropic | +0.00567 [+0.00436, +0.00700] | +0.01272 [+0.01115, +0.01439] |
| 64 modes | Resting − spectral | +0.00639 [+0.00520, +0.00760] | +0.01048 [+0.00912, +0.01185] |
| 64 modes | Resting − spectral (faces) | +0.00592 [+0.00450, +0.00735] | +0.01039 [+0.00851, +0.01229] |
| 64 modes | Resting − spectral (arrows) | +0.00638 [+0.00404, +0.00892] | +0.01009 [+0.00812, +0.01210] |
| 64 modes | Resting − spectral (hands) | +0.00686 [+0.00476, +0.00900] | +0.01095 [+0.00844, +0.01358] |
| 64 modes | Resting − spectral (rested) | +0.00597 [+0.00430, +0.00787] | +0.01123 [+0.00905, +0.01352] |
| 64 modes | Resting − spectral (deprived) | +0.00681 [+0.00531, +0.00839] | +0.00972 [+0.00776, +0.01162] |

In the equal-rank comparison after geometric conditioning, resting-minus-structural fold estimates were −0.00624, −0.00665, −0.00458, −0.00553, −0.00625, −0.00678 in left V1 and +0.00211, −0.00529, −0.00178, −0.00101, +0.00296, −0.00100 in left PCC.

After structural conditioning, resting-minus-spectral estimates in the six folds were +0.00575, +0.00951, +0.00759, +0.00487, +0.00509, +0.00551 in left V1 and +0.01301, +0.00696, +0.01090, +0.00776, +0.01514, +0.00909 in left PCC. The corresponding simultaneous 95% intervals were [+0.00504, +0.00778] and [+0.00894, +0.01206], using Bonferroni adjustment for the two pooled post-conditioning contrasts within each region.

### Supplementary Note 4 Molecular atlas correspondence in left V1

We selected the eight public group-average PET/SPECT annotations used in the reported EigenBrain panel^2^ and obtained the reference maps and registration-fusion coordinates from neuromaps^3^. We sampled each volume on fsLR 32k using linear interpolation, then used the same left-hemisphere ribbon mapping and frozen nonlinear transform as in Supplementary Note 3. All 337 voxels passed the coverage rule for all eight maps. From each mapped annotation we projected out the constant, 48 geometric and 16 structural directions. We measured the fraction of residual squared spatial norm captured by the frozen rank-16 resting basis, averaging equally over the four source systems.

For the spatial null, we applied a common random sign vector to the eight sets of residual spectral coefficients in each of 9,999 draws. This preserved each map’s spatial spectrum and the pairwise inner products among maps. We used a one-sided plus-one test for excess occupancy of the equally weighted panel and Holm correction for the eight marker-level tests. Projections onto the original 30 frozen controls per source provide a descriptive comparison.

The resting bases captured 15.24% of the residual energy on average across the panel, compared with 10.93% under the joint null (+4.32 percentage points, P = 0.0043). DAT was the sole marker with a Holm-adjusted P below 0.05 (0.0392). The excess corresponded to 0.041 percentage points of the mean-centred original map energy across markers and 0.036 for DAT. The test concerns spatial correspondence in a single region using previously selected population atlases.

Supplementary Table 4 | Frozen resting-basis occupancy of eight molecular annotations. Retained energy is expressed as a percentage of the original mean-centred map. Occupancies use the residual energy as denominator and the difference is in percentage points.

| **Marker** | **Retained (%)** | **Rest (%)** | **Frozen controls (%)** | **Joint null (%)** | **Difference (pp)** | **Raw P** | **Holm P** |
| --- | --- | --- | --- | --- | --- | --- | --- |
| 5-HT1A | 0.808 | 19.37 | 11.23 | 10.88 | +8.49 | 0.0239 | 0.1434 |
| 5-HTT | 1.064 | 19.12 | 11.30 | 11.02 | +8.09 | 0.0172 | 0.1204 |
| D2 | 0.748 | 19.63 | 14.10 | 13.99 | +5.63 | 0.0850 | 0.4250 |
| DAT | 0.352 | 21.16 | 11.09 | 10.96 | +10.21 | 0.0049 | 0.0392 |
| H3 | 1.547 | 10.10 | 12.45 | 12.34 | −2.23 | 0.7157 | 1.0000 |
| VAChT | 24.292 | 7.34 | 8.35 | 8.05 | −0.70 | 0.5606 | 1.0000 |
| MOR | 0.521 | 13.28 | 10.59 | 10.84 | +2.44 | 0.2143 | 0.7380 |
| KOR | 11.015 | 11.94 | 9.26 | 9.34 | +2.60 | 0.1845 | 0.7380 |

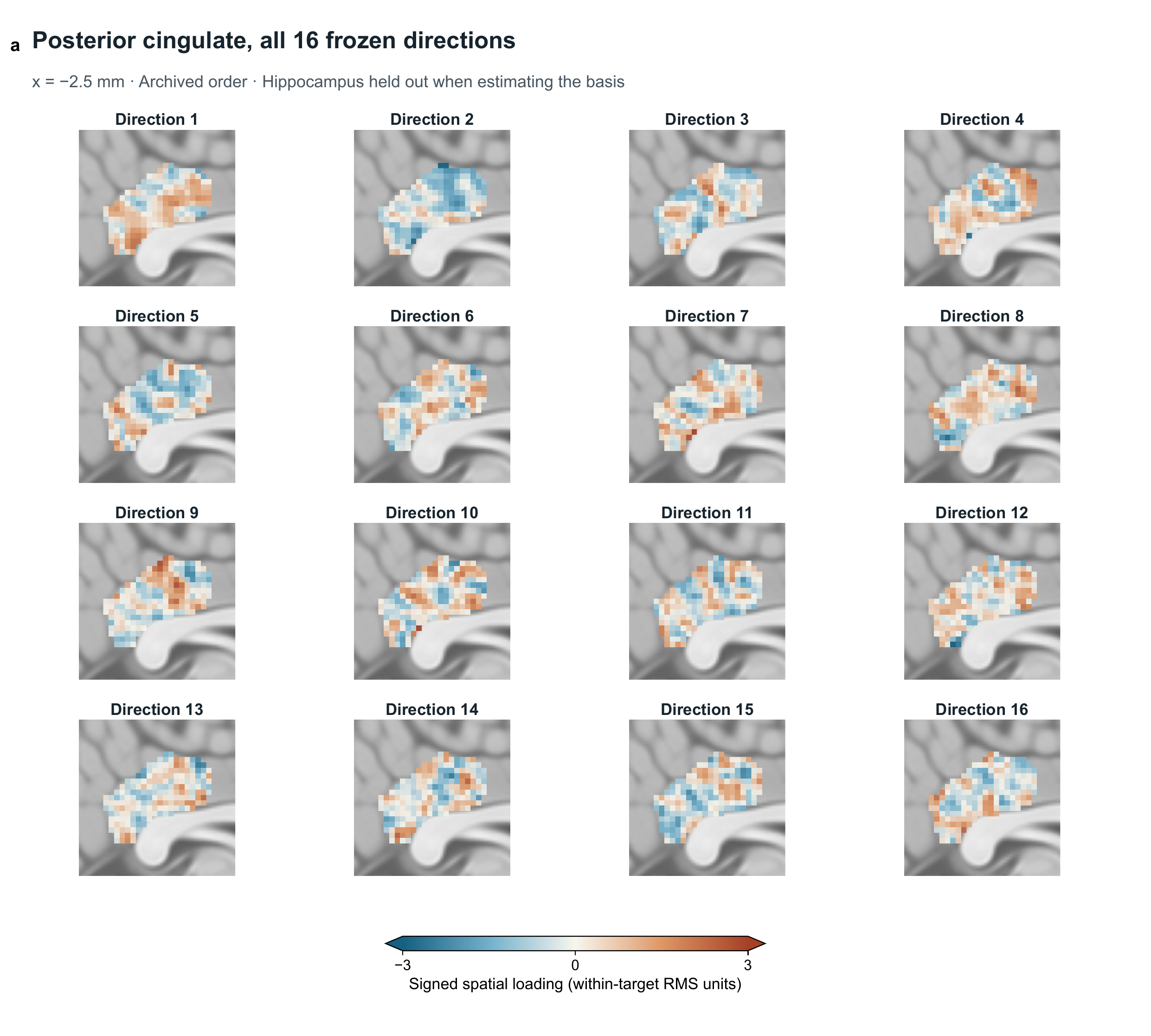

*Supplementary Fig. 1 | Frozen resting directions in posterior cingulate cortex and left primary visual cortex. a, Posterior cingulate cortex (PCC) at MNI x = −2.5 mm. b, Left primary visual cortex (V1) at MNI z = +5.5 mm. Each panel shows all 16 directions in archived order from the basis estimated with the hippocampus held out. The illustrated weights precede participant-specific conditioning. Slices were selected by maximum target coverage on the native 2-mm grid. Colours indicate signed loadings in within-target root-mean-square units with saturation at ±3. The sign of each direction can be reversed without changing the subspace.*

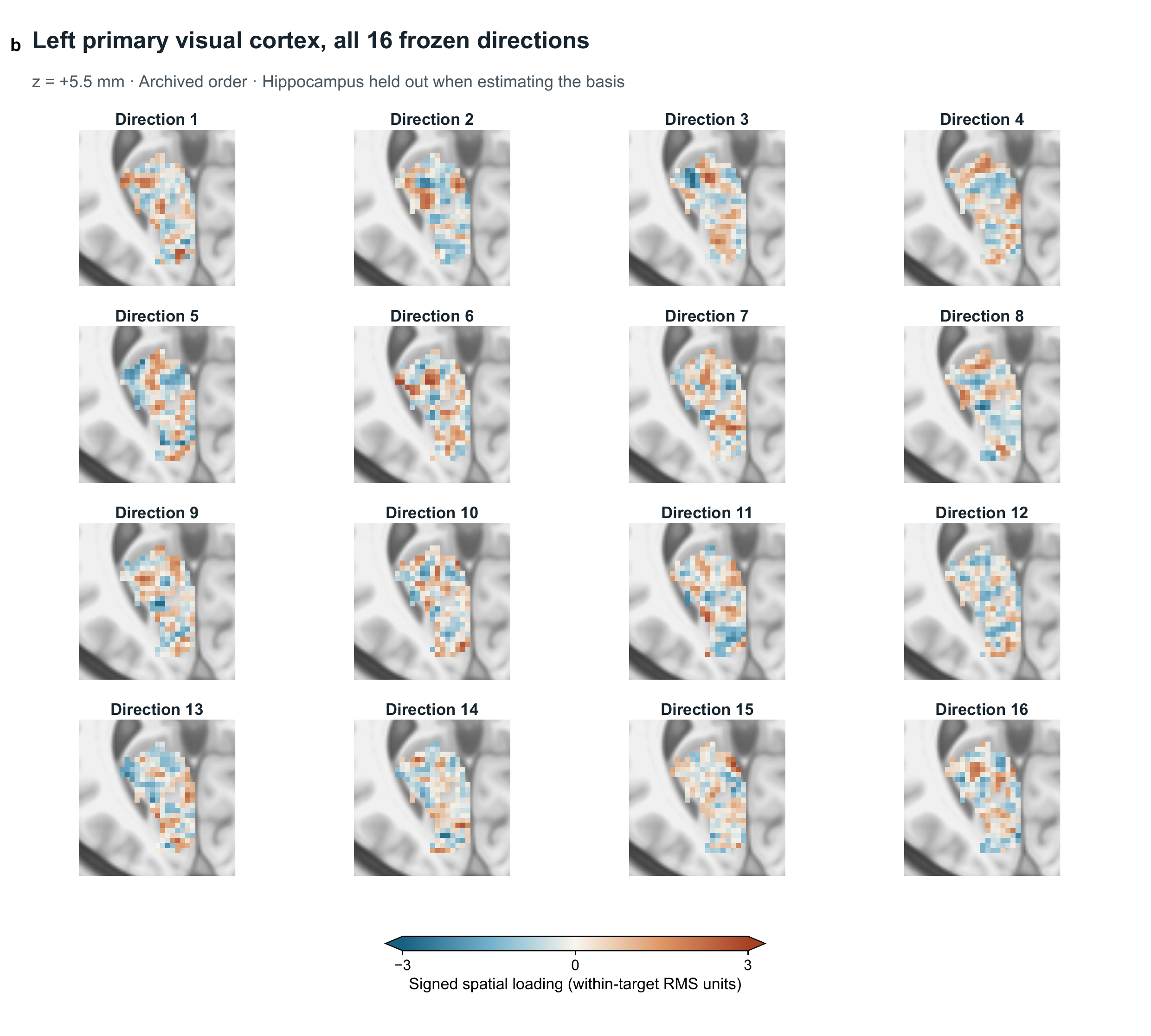

*Supplementary Fig. 1 (continued) | b, Left primary visual cortex. The order and colour scale follow those described in the figure legend on the preceding page.*

### Supplementary Note 5 Geometry and resting directions across HCP surface regions

We reused real-timing LR/RL effect-size maps for emotion and working memory from the 155 HCP participants in Fig. 3, retaining the same six folds. Surface targets followed HCP-MMP1.0 on the fsLR 32k mesh^4^. Left/right vertex counts were 882/739 for angular PGi/PGp/PGs, 734/768 for lateral prefrontal 46/9-46d/a9-46v/p9-46v, 839/810 for primary motor area 4 and 831/787 for V1. The rank-16 resting basis came from pooled remote connectivity in 48 HCP donors disjoint from the task sample. Maps and geometric modes were weighted by the square root of vertex area.

We removed the constant and first 32 geometric modes, then compared the next 16 geometric modes with 16 resting directions. We subsequently removed all 48 geometric modes and compared the residualized resting directions with 199 rank-matched controls preserving power in the residual mesh-Laplacian spectrum. Control scores were combined by log-mean-exp. We fitted task-specific covariance with 20% isotropic shrinkage and estimated residual variance in the training folds. Held-out Gaussian log density per residual dimension was averaged equally across tasks and runs within participant.

The additional geometric modes scored higher at equal rank in all eight regions. After full geometric conditioning, the six-region mean resting-minus-spectral gain was 0.00753 per residual dimension (simultaneous 95% CI 0.00701 to 0.00803).

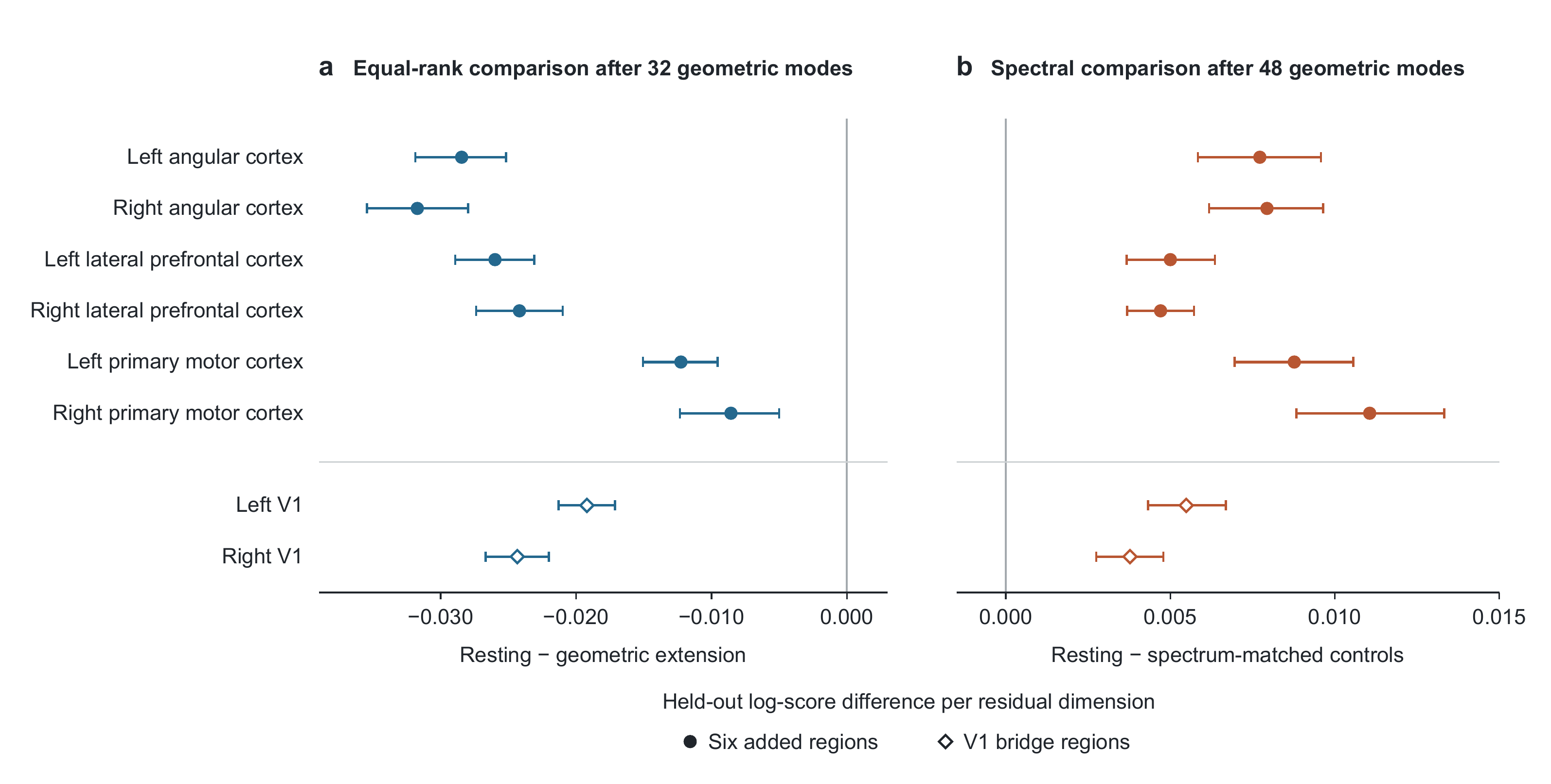

*Supplementary Fig. 2 | Additional geometric modes and residual resting directions in HCP surface regions. a, Resting minus additional geometric directions after 32 modes. b, Resting minus spectral controls after 48 modes. Points show mean participant-level differences (n = 155). Filled circles denote new targets and open diamonds denote V1 comparison regions. Horizontal scales differ by panel. Bars show simultaneous 95% intervals from 20,000 paired participant bootstrap draws within fixed folds, conditional on fitted models. Regional Bonferroni families cover six new targets and two V1 comparison regions separately, and in b include both archived resting-basis contrasts. The six-region mean interval covers the two aggregate contrasts. Family relationship data were unavailable.*

### Supplementary Note 6 Resting directions after 48 geometric modes on the original voxel supports

We retained the original common supports in PCC (809 voxels), left V1 (337 voxels) and right V1 (382 voxels) and extended the nuisance subspace to the constant and 48 mapped geometric modes. PCC used the first 24 modes from each hemisphere with the original ribbon weights. V1 used the first 48 ipsilateral modes. Within each target, for each of four remote source families, we orthogonalized the 16 frozen ds000201 resting directions to these nuisance modes. We regenerated 30 rank-matched controls per source by sign randomization in the residual eigenspace of the 10-mm Gaussian distance kernel, preserving power in each spectral mode. Both cohorts used the same conditioned resting directions and controls.

We scored 324 effect-size maps and 324 z-statistic maps from 54 ds000201 participants across three tasks and two sleep states, and 620 effect-size maps from 155 HCP participants across two tasks and two runs. We used the original six participant folds in each cohort. In ds000201, in each fold we also subtracted task-by-state group maps estimated from the 45 training participants from both training and held-out maps. The HCP comparison used the archived effect-size maps.

We fitted task-specific covariance with 20% isotropic shrinkage and estimated isotropic residual variance in the training folds. Scores were held-out Gaussian log densities per residual dimension. For each source, we combined the 30 dimension-normalized control scores by log-mean-exp. We averaged differences across the four sources, tasks and acquisitions within each participant, then averaged across participants.

Supplementary Table 5 | Held-out resting-minus-spectral log score after 48 geometric modes, per residual dimension. Brackets show simultaneous 95% intervals from 20,000 paired participant resamples within fixed folds, conditional on fitted models. Bonferroni families covered both resting contrasts (against spectral controls and against geometry alone) over three regions and two centring variants per ds000201 map representation, and over three regions in HCP.

| **Region** | **ds000201 Effect size Original** | **ds000201 Effect size Centred** | **ds000201 z statistic Original** | **ds000201 z statistic Centred** | **HCP Effect size Original** |
| --- | --- | --- | --- | --- | --- |
| PCC | +0.00707 [0.00596, 0.00818] | +0.00700 [0.00589, 0.00813] | +0.00694 [0.00589, 0.00801] | +0.00691 [0.00585, 0.00801] | +0.00549 [0.00459, 0.00663] |
| Left V1 | +0.00669 [0.00516, 0.00834] | +0.00660 [0.00502, 0.00831] | +0.00623 [0.00495, 0.00762] | +0.00622 [0.00480, 0.00774] | +0.00862 [0.00638, 0.01200] |
| Right V1 | +0.00590 [0.00464, 0.00726] | +0.00590 [0.00461, 0.00728] | +0.00544 [0.00424, 0.00677] | +0.00539 [0.00419, 0.00671] | +0.00729 [0.00566, 0.00977] |

### Supplementary Note 7 Prediction of cognitive scores from working-memory maps

We predicted two HCP cognitive scores: the age-adjusted NIH Toolbox Total Cognition Composite (CogTotalComp_AgeAdj) and the number of correct responses on the 24-item Penn Progressive Matrices test (PMAT24_A_CR). We reused the participant split from a seven-contrast screen that selected the contrast with the highest LR–RL Pearson correlation of the whole-cortex occupancy gain in the calibration set, with a minimum of 0.10. Working memory ranked first in this screen before cognitive scores were used. The frozen split contained 61 calibration participants and 93 holdouts. For each cognitive endpoint, one holdout lacked the score and one lacked a required covariate, leaving 91 for evaluation.

We used area-weighted 2-back minus 0-back effect maps on the common cortical surface. Each map was projected off the constant and 32 geometric modes per hemisphere and scaled to unit residual norm. We projected each acquisition onto 16 frozen resting directions per hemisphere or the corresponding rank-matched spectral controls. The resting basis came from 48 HCP resting donors disjoint from the task sample. We averaged signed projections across the LR and RL acquisitions to obtain 32 coefficients per participant for each model.

We fitted the covariate model by ordinary least squares with an intercept, sex, mean relative root-mean-square motion across runs and mean spectral occupancy. For each model, we added the 32 coefficients using ridge regression, with covariate adjustment and feature scaling fitted within training sets. We selected the penalty separately for the resting model and each of the 199 spectral models by five-fold cross-validation on the calibration participants (penalties 0.1, 1, 10, 100 and 1,000). The final models were fitted on all 61 calibration participants.

The mean outcome in the calibration sample gives the reference prediction and has held-out R² = 0. Negative R² indicates greater squared prediction error than this constant predictor. Of the 199 matched spectral models, 3 reached or exceeded the resting model for total cognition and 10 did so for Penn Progressive Matrices.

Supplementary Table 6 | Held-out prediction of HCP cognitive scores. R² is relative to the calibration-mean prediction. The two ΔR² columns compare the resting model with the covariate model and with the mean of 199 spectral model R² values. The spectral-comparison intervals use 20,000 paired resamples of held-out participants, conditional on the fitted models. Prediction r is Pearson correlation between resting-model predictions and measured scores.

| **Cognitive measure** | **Covariate R²** | **Resting R²** | **Mean spectral R²** | **ΔR² vs covariates** | **ΔR² vs spectral [95% CI]** | **Pearson r** |
| --- | --- | --- | --- | --- | --- | --- |
| NIH Toolbox total cognition (age-adjusted) | −0.078 | 0.117 | −0.038 | +0.195 | +0.156 [0.044, 0.265] | 0.412 |
| Penn Progressive Matrices (number correct) | 0.047 | 0.095 | 0.057 | +0.048 | +0.038 [0.021, 0.058] | 0.312 |

### Supplementary Note 8 Held-out prediction of cross-task similarity in posterior cingulate cortex

We used the original six folds of nine participants from ds000201 to test whether models fitted on five folds could predict the spatial similarity of effect-size maps in the sixth. We averaged squared cosines between maps from different held-out participants in the same sleep state, using both task assignments for each pairing of faces, arrows and hands. The first analysis used 1,483 voxels shared across all runs in the Fig. 2 target, after removing a constant, 16 smooth directions and 16 local connectivity directions. We restricted and re-orthogonalized the original 30 spectral controls per source on this support. The second analysis used the frozen 809-voxel support after removing a constant and 48 geometric modes, with the corresponding frozen controls.

For each source family, we fitted a zero-mean Gaussian with task-specific covariance in the rank-16 basis (shrinkage 0.20) and task-specific isotropic variance outside it. We estimated the expected square cosine using 4,096 simulated coefficient vectors per task and the analytic second moment of the isotropic directions. The primary comparators used a shared covariance shape in the resting basis while retaining each task’s covariance trace and residual variance, or the same task-specific covariance fit in each spectral basis with equal weighting. A secondary model added a task-specific signed mean to the resting task-specific covariance. We evaluated mean squared prediction error, weighting folds, source families, states, task pairs and task assignments equally.

The resting task-specific model had lower prediction error than the spectral mixture on both supports. Within the resting basis, models with a shared covariance shape or an added signed mean gave slightly lower error than the zero-mean task-specific model (Supplementary Table 7). All models underestimated the mean squared cosine for each of the three task pairs. After geometry conditioning, the observed mean was 0.00325 and the task-specific resting prediction was 0.00143.

Supplementary Table 7 | Held-out prediction of cross-task map similarity in posterior cingulate cortex (n = 54). Positive values indicate lower mean squared error for the task-specific resting model. The two primary comparisons per support have simultaneous 95% intervals. The joint criterion required both intervals to lie above zero. The signed-mean comparison has a pointwise 95% interval. All intervals use 20,000 within-fold participant bootstrap draws with model fits held fixed. We weighted each distinct participant pair by the product of its two resampling counts.

| **PCC support** | **Comparator** | **MSE reduction (×10⁻⁷)** | **95% CI (×10⁻⁷)** |
| --- | --- | --- | --- |
| Fig. 2 common support | Spectrum-matched mixture | +1.405 | [1.156, 1.707] |
| Fig. 2 common support | Shared covariance shape | −0.134 | [−0.163, −0.109] |
| Fig. 2 common support | Task mean plus covariance | −0.066 | [−0.077, −0.055] |
| 48 geometric modes | Spectrum-matched mixture | +3.435 | [2.879, 4.015] |
| 48 geometric modes | Shared covariance shape | −0.376 | [−0.446, −0.310] |
| 48 geometric modes | Task mean plus covariance | −0.193 | [−0.222, −0.165] |

### Supplementary Note 9 Sign alignment of the Figure 2 coefficients

Restricting a frozen subspace to an individual mask can change the signs returned by QR decomposition. We recovered the original signed coefficients for all five targets and both map representations. We reproduced the original 51,840 held-out scores, then set the QR diagonal to be positive relative to the ordered frozen columns for both resting and spectral bases. This changed only the signs of coefficients. Individual masks, nuisance projections, coefficient energy, model settings and the six participant folds were retained.

We repeated the full-space log-score comparison using the original participant averaging, the 20,000-draw participant bootstrap, the 100,000 one-sided sign flips and correction across three comparators in each map representation. The corrected test decisions were unchanged for all three comparators in both map representations.

Supplementary Table 8 | Figure 2 results before and after sign alignment. Differences are the zero-mean resting model minus each comparator in held-out log-score units per target dimension (×10⁻³, n = 54). Intervals use participant paired resampling, conditional on the fitted models. Corrected q values use the original within-map-representation comparison families.

| **Map** | **Comparator** | **Original** | **Sign-aligned** | **Aligned 95% CI** | **Aligned q** |
| --- | --- | --- | --- | --- | --- |
| Effect size | Task-specific mean | +0.184 | +0.179 | [0.110, 0.247] | 1.5e-05 |
| Effect size | Isotropic | +53.890 | +53.935 | [47.802, 60.216] | 1.5e-05 |
| Effect size | Spectral mixture | +0.531 | +0.468 | [−0.236, 1.156] | 0.1 |
| z statistic | Task-specific mean | +0.185 | +0.181 | [0.118, 0.242] | 1e-05 |
| z statistic | Isotropic | +9.411 | +9.468 | [8.801, 10.151] | 1e-05 |
| z statistic | Spectral mixture | +1.706 | +1.679 | [1.179, 2.164] | 1e-05 |

### Supplementary Methods

#### Timing surrogates and global signal regression

For every surrogate, target–source profiles, held-out-source bases, and cross-run scores were recomputed using the same fixed spatial projection and ranks. The participant endpoint was the intact captured reliable energy minus the mean captured energy across 19 surrogates, averaged across directions, sources, and ranks. We also computed “excess-minus-null,” which first subtracts the matched random-subspace expectation. Preservation of spectra and second moments was checked numerically for every participant; the maximum reported relative error was 2.85x10−15 in the non-GSR analysis and 3.06x10−15 in the GSR analysis.

The 19 surrogates were chosen as a computationally tractable participant-level Monte Carlo estimate, not to provide fine individual randomization p values. Stability was assessed by comparing the first nine with the final ten surrogates and by computing participant-level Monte Carlo standard errors.

For the GSR branch, the full 91,282-grayordinate HCP run was loaded after the four-frame discard. The mean across all grayordinates at each frame was used as the global signal and regressed within run during the same detrending, standardization, and band-pass operation. The target and source supports were then extracted and the complete common-phase analysis repeated. No outcomes were used to choose between non-GSR and GSR branches. We report both because GSR can remove systemic artifacts but can also remove neural common variance and change correlations^5,6^.

#### Psilocybin preprocessing and sensitivity analysis

Pharmacological analysis used OpenNeuro ds006110 version 1.2.1^7,8^. Fifty-seven participants had equal-length pre-dose and post-dose resting scans after the prespecified motion-quality rule. Inputs were fMRIPrep 22.0.2 multi-echo-combined BOLD images in MNI152NLin2009cAsym space (TR 0.91 s; 504 frames before discarding the first 10)^9^. Denoising used a 36-parameter nuisance model, linear trend, interpolation of frames with FD above 0.5 mm and 0.01-0.08 Hz zero-phase filtering. The frozen target coordinates, remote bases, ranks and spatial-spectral controls were transferred without fitting to the pharmacological outcomes. Participant-level pre-post changes were evaluated at ranks 1, 2, 4, 8 and 16; five-target BH families were applied within rank. A strict subset required mean FD below 0.20 mm in both sessions. The transferred analysis tested scaffold preservation across the pre-dose and post-dose sessions.

#### Coverage, aggregation and audit details

Primary summaries retained the participant as the independent unit. Scores were first averaged across source and train–test direction within participant and rank, then across the five fixed ranks for the principal participant endpoint. We report group means, medians, numbers of positive participants, 10th and 90th percentiles for the timing analyses, and leave-one-participant-out ranges of the group mean. No participant was removed on the basis of an effect value.

All cohort plans, supports, scripts, manifests, and outputs were hashed. Independent review scripts reconstructed participant and group summaries from archived score grids; checked row counts, unique keys, algebraic identities, basis orthogonality, code hashes, spatial partition identities, phase-null preservation, and archive checksums; and compared reconstructed values with reported tables. Reviews did not independently rerun every raw BOLD preprocessing step.

Task-map coverage was audited within every target. Arrows and hands analyses were repeated after requiring mean target coverage of at least 0.95, yielding cell sizes of n=52-62. A leave-one-participant-out task reference was used to remove the same-task, same-state population-average topology before rescoring. A balanced task by state by region decomposition described fixed task/state/region effects, stable person effects, person-context interactions and highest-order residual variance. State contrasts were treated as secondary because they were not the primary design target.

The faces, arrows-hands, direction-transfer, rotation and generative-model archives were independently reviewed after completion. Review scripts reconstructed score identities, participant aggregation, sign-flip inference, correction, restricted-tail quantities and frozen-basis/control checksums from stored outputs. For the generative comparison, all 51,840 held-out full-space scores were reaggregated; participant contrasts and inferential quantities agreed to below 10^-16, and the largest displayed-summary discrepancy was 3.64x10^-12.

In the balanced 54-participant sample, a descriptive variance partition assigned approximately 3% of centred variance to a stable person main effect, about 63% to person-by-context interactions and about 24% to the highest-order residual. In the across-participant signed-direction tests, the strongest cell was arrows in left V1 (q ≈ 0.086 for effect-size maps and q ≈ 0.129 for z-statistic maps).
